# Designing *de-novo* proteins with low host-cell toxicity through protein language model screening

**DOI:** 10.64898/2026.12.04.771467

**Authors:** Douglas H. Chang, Hongshan Zhang, Alyaa El-Guindy, Morgan L. Handojo, Do-Wook Kim, Kaci L. Erwin, Paola Carneiro, Siri Kothapalli, Dennis C. Wylie, Vishwanath R. Iyer, Chien-Hui Ma, Kevin J. Forsberg, Ilya J. Finkelstein, Andrew D. Ellington, Claus O. Wilke

## Abstract

*De-novo* protein-design pipelines currently do not account for host-cell toxicity that may arise during and after expression of designed constructs. As a consequence, toxicity of designed constructs can lead to otherwise avoidable attrition during functional screening. We observe that in a library of ~7,000 computationally designed peptide binders, approximately 30% are toxic to host bacteria in a pooled growth assay. Using a classifier built on top of the protein language model ESM-C, we demonstrate that toxicity can be predicted from amino acid sequence alone. Notably, the toxicity of proteins generated by leading binder design programs such as BindCraft, RFdiffusion3, or BoltzGen can be predicted by a classifier trained exclusively on BindCraft-designed sequences. In addition to our toxicity metric, we also develop natural-sequence similarity as a metric that enriches for less-toxic and more recoverable designs. Our combined predictor, which we call ToxSynFilter (Toxicity and Syntheticness Filter), integrates host-toxicity prediction with optional natural-sequence-similarity prediction for identification of the most promising non-toxic candidates. Furthermore, we identify the widely used inverse folding model ProteinMPNN as a major source of toxic designs, and we demonstrate that the default low sampling temperature is particularly problematic. However, toxic sequences can be resurfaced at higher ProteinMPNN sampling temperatures and subsequently scored for toxicity with ToxSynFilter. In combination, these strategies enable the design of *de-novo* proteins with substantially reduced risk of host-cell toxicity.

**Significance statement:** Computer-guided protein design has seen many success stories in recent years, but nevertheless failure at the *in-vitro* validation stage remains all too common. One underexplored reason for failure is toxicity, where the designed protein harms the cell that is expressing it. Here, we show that toxicity is frequent in designed sequences, and we demonstrate that we can computationally predict whether a designed sequence will be toxic or not. Our predictions generalize across popular design pipelines and identify candidates lost from bacterial and human immune-cell screens. We argue that potentially toxic sequences should be removed during protein design campaigns, and we also propose a strategy to rescue toxic designs by resurfacing. Our work highlights host-cell toxicity as a predictable and partly preventable bottleneck in protein design, and it provides tools to reduce experimental failures and costs due to unexpected toxicity of designed constructs.

## Introduction

Deep learning has substantially improved the throughput and experimental success of *de-novo* protein design, enabling the creation of enzymes (1, 2), self-assembling architectures (3, 4), and molecular binders against diverse targets (4–6). In particular, binder design has gained considerable traction through popular tools, such as BindCraft (5), BoltzGen (6), or RFdiffusion3 (7), and applications ranging from biosensing to targeted therapeutics (8–10). However, recent large-scale studies also reveal substantial experimental attrition. In a large-scale binder design campaign, about 27% of 1.4 million ordered designs were not detected before functional selection in phage-display assays (11). Similarly, in a global mammalian CAR-T expressed binder-design competition, 204 of 12,000 submitted designs could not be cloned, and approximately 5,000 (42%) were additionally lost during pooled CAR-T proliferation screening (10). These findings establish sequence recovery as a major limitation in *de-novo* protein design, yet most pipelines lack a precise way to screen for this liability during candidate downselection.

Current binder-design workflows tend to optimize and filter candidates using criteria such as structural confidence (12–14), interface geometry (5, 12), and predicted solubility (5, 6), but they generally do not evaluate whether expressing a sequence imposes a fitness burden on the host cell. This burden, which we refer to here as “host toxicity,” may arise from competition for cellular expression machinery (15, 16), aberrant interactions with cellular macromolecules (17, 18) and membranes (19–21), or aggregation-associated proteotoxicity (22–24), to name a few potential mechanisms. The lack of host-toxicity assessment is particularly relevant for bacteria, because bacterial systems support multiple stages of many high-throughput protein-screening workflows: *Escherichia coli* is commonly used for library propagation and protein expression in cellular and phage-display assays (11, 25), while bacterial lysates or their purified machinery are used in *in-vitro* transcription and translation systems (26, 27). Sequence-dependent toxicity may therefore eliminate otherwise promising designs before their intended function can be evaluated, but established approaches for screening this failure mode remain limited.

Here, we evaluate whether expression-associated host toxicity can be predicted and mitigated in *de-novo* miniprotein design. Using an inducible pooled depletion assay in *E. coli,* we quantify the effects of approximately 7,000 designed and 28,000 metagenomically-mined (28) putative anti-CRISPR sequences on host fitness. We find that designed sequences differ markedly from natural miniproteins, and that we can predict expression-associated host toxicity using a protein-language model-based (29) screening tool, ToxSynFilter (Toxicity and Syntheticness Filter). Finally, we use this tool to engineer and mitigate designed protein host toxicity.

## Results

### *De-novo* designed binders are frequently toxic in bacteria

To investigate host-cell toxicity, we developed a high-throughput pooled Next-Generation Sequencing (NGS)-based depletion assay in *E. coli* (**Figure 1a**). Each protein design was cloned into a plasmid with an inducible promoter. Upon induction, the cells harboring plasmids with toxic sequences depleted from the population over multiple generations of growth, while nontoxic ones remained. Differential abundance was measured by sequencing (**Methods**). We used this assay to screen a pooled library of 7,334 in-house BindCraft-designed putative binders targeting CRISPR nucleases (**Supplemental Table 1**), alongside 30,068 metagenomically-mined putative natural anti-CRISPRs (28). We note that these libraries were not systematically evaluated for binding or function. Nevertheless, they were purposefully designed against plausible CRISPR functional sites (BindCraft designs) or selected with the intention to discover functional hits (Metagenomically mined, **Methods**). And indeed we did discover some functional anti-CRISPRs from the BindCraft library (*Kim, Do-Wook, et al., manuscript in preparation*). Before induction, 7,286 (99.3%) BindCraft and 28,812 (95.8%) metagenomically-mined sequences were retained after cloning and transformation; after sequencing and quality-filtering reads (**Methods**), 6,759 BindCraft and 28,183 metagenomic sequences remained for analysis (**Supplemental Figure 1**), supported by strong biological replicability (**Supplemental Figure 2, Supplemental Figure 3**).

**Figure 1.**
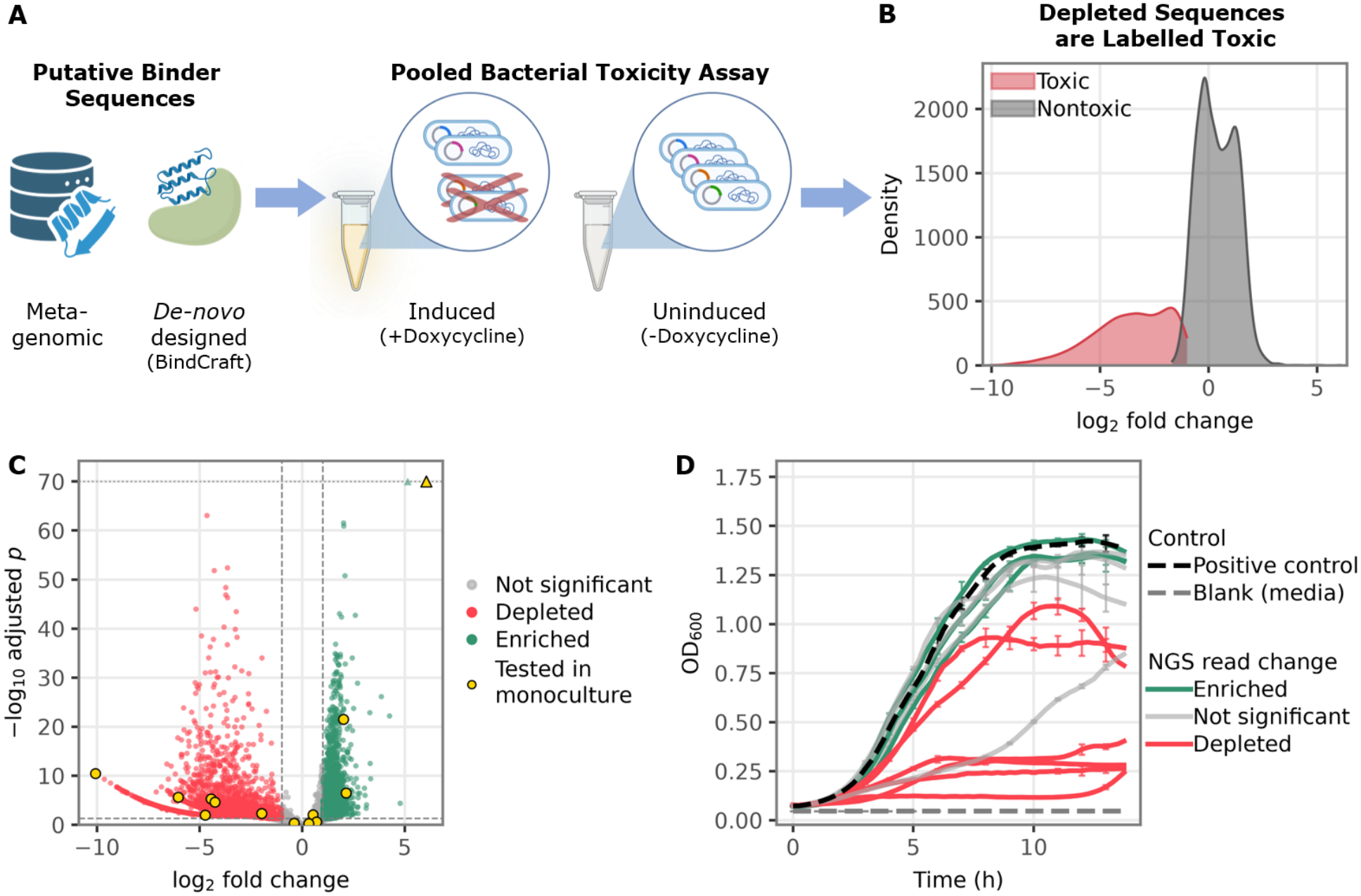
An NGS-based depletion assay enables high-throughput screening of bacterial toxicity. (A) Setup of NGS-based toxicity assay and model training. About 28,000 metagenomic anti-CRISPRs and 7,000 putative, designed anti-CRISPRs were transformed into *E. coli* and grown over fourteen generations; at the endpoint, the cells were harvested and had their plasmids extracted for NGS amplicon sequencing. (B) Amplicon sequencing results show significantly depleted sequences, which were labelled as “toxic” in red; the remaining sequences (either non-significantly changed or enriched) were labelled “nontoxic.” This dataset was used for downstream model training. Representative density plots of BindCraft library sequences after fourteen generations of growth, comparing between uninduced versus induced conditions are shown. (C) Amplicon sequencing volcano plot representation shows both depleted and enriched sequences. Log_2_-fold sequence abundance changes after 14 generations of induction of the BindCraft-designed library are shown. Red = depleted, green = enriched, gray = no significant difference. Sequences selected for monoculture testing are shown in yellow. (D) Depleted sequences in the pooled NGS assay showed measurable growth inhibition whereas enriched ones did not in monoculture growth assays. Sequences that neither significantly enriched nor depleted had variable growth behavior, but the majority remained nontoxic. Error bars are standard deviations of three growth replicates.

We observed clear induction-dependent depletion and enrichment in both libraries over 14 generations of bacterial growth (**Figure 1b-c, Supplemental Figure 4a, Supplemental Figure 5**), whereas uninduced populations remained stable over the same period (**Supplemental Figure 6**), demonstrating that any sequence depletion was due to the downstream effects of transcription and translation of library sequences. Sequences that were in the significantly depleted group were labelled “toxic” while all others were labelled “nontoxic” for downstream model training and classification (**Figure 1b**). Of the sequences screened in the NGS-depletion assay, a representative subset spanning a range of diverse log_2_-fold read count changes was selected for testing in monoculture growth experiments as an orthogonal test for toxicity (**Figure 1c, Supplemental Figure 4a**). Monoculture results agreed well with NGS-depletion. Significantly enriched sequences led to no growth burden, whereas ones with significant depletion led to slower growth or near-complete growth arrest (**Figure 1d, Supplemental Figure 4b**). This trend was consistent with results seen for the metagenomic library (**Supplemental Figure 4c**), except for one construct that depleted in NGS but was nontoxic in monoculture. A complementary *in-vitro* transcription and translation (IVTT) assay additionally revealed a modest but statistically significant association between IVTT toxicity and NGS depletion (**Supplemental Figure 7**), suggesting that some sequence-dependent inhibitory effects may extend to cell-free expression systems. Importantly, functional inhibitors were not significantly toxic in the NGS-depletion assay nor in monoculture assays (**Supplemental Table 2**, **Supplemental Figure 8**), indicating that host fitness burden is not a requirement for binding activity; this observation supports screening out potentially toxic sequences prior to wet-lab functional assays.

From our NGS-depletion assay we observed that, of the BindCraft-designed binders, 30% demonstrated at least 2-fold depletion upon induction, compared to only 7.7% of the metagenomically-mined counterparts under the same conditions over 14 generations (**Figure 2a**). When we mapped the combined dataset into ESM-C embedding space and labeled sequences by toxicity or origin, we observed that BindCraft-designed sequences generally overlapped with toxic sequences in this representation (**Figure 2b,c**). Overall, these results highlight host toxicity as a substantial consideration for computational binder design, and they motivated us to explore how toxicity and naturalness can be prioritized in *de-novo* design.

**Figure 2.**
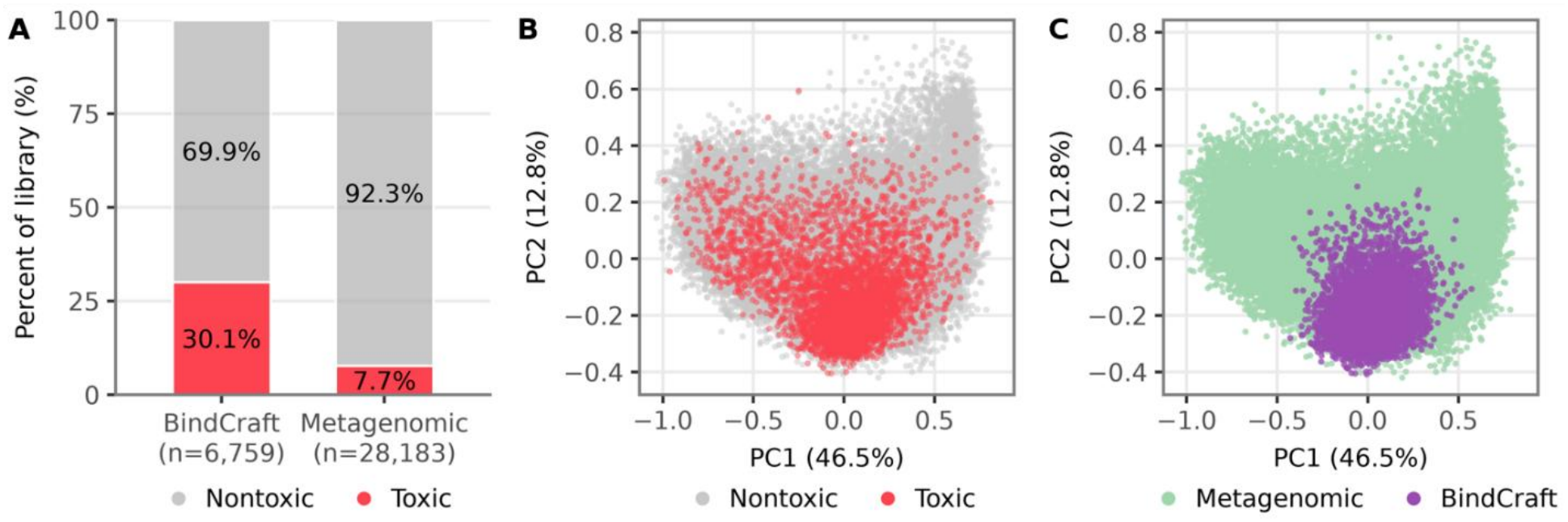
Synthetic putative binders are more frequently toxic than natural ones and account for most observed toxicity. (A) Toxicity by sequence origin. About 30% of sequences in the BindCraft library were depleted over 14 growth generations compared with fewer than 8% of metagenome-derived sequences under the same assay conditions. (B–C) BindCraft sequences overlap in sequence space with toxic sequences across both libraries. Both panels show a principal component analysis (PCA) of ESM-C embeddings for all sequences in the NGS toxicity assay, computed with 20 components and shown as PC1 versus PC2, colored by toxicity (B) and library origin (C).

### BindCraft sequence toxicity and naturalness can be predicted with high precision

The high prevalence of toxicity among BindCraft-designed sequences (**Figure 2**) presents an opportunity to improve generative protein design. We investigated whether host-cell toxicity could be predicted directly from sequence, as this capability would enable designs to be screened before costly downstream synthesis and testing. In addition to toxicity, we evaluated sequence naturalness as a screening metric, motivated by the overlap between designed and toxic sequences in embedding space (**Figure 2b, c**). A separate UMAP analysis further motivated this choice: BindCraft sequences that clustered with natural-source sequences had significantly lower frequency of toxicity than ones that did not (**Supplemental Figure 9**). Thus, the ability to predict sequence naturalness could further enrich for nontoxic sequences.

We trained ensemble classifiers across five random seeds determining the train-test split, to predict toxicity and naturalness from ESM-C sequence embeddings (**Figure 3a, Methods, Supplemental Figure 10**). We prioritized precision to minimize false positives. Due to an initial ablation experiment suggesting that toxicity could not be generalized between the two libraries (**Supplemental Figure 11**), we trained separate toxicity classifiers per library source (BindCraft vs metagenomically-mined). After model selection and threshold freezing (**Methods, Supplemental Table 3**), we evaluated both classifiers on held-out test data on all random seeds. For simplicity, we report metrics on a representative seed that yielded median precision and recall (**Supplemental Figure 12**). Both classifiers performed well above chance (Area Under the Receiver Operating Characteristic Curve; AUROC = 0.73 for BindCraft, 0.76 for metagenomic; **Supplemental Figure 13**). However, the BindCraft-library toxicity classifier performed with much higher average precision than the metagenomic-library counterpart, at 0.55 versus 0.19, respectively (**Figure 3b**). Toxicity is therefore much more predictable for BindCraft-designed sequences, enabling a BindCraft-trained, high-precision 5-seed ensemble filter—which we call “ToxFilter”—for prioritizing designs before wet-lab screening (**Figure 3c**, **Supplemental Figure 13**). ToxFilter’s decision boundary was set to levels that yielded approximately 75% precision on out-of-fold training data, and accordingly, its performance on held-out test data was similar, at 75.5% precision for the representative seed (**Methods**, **Figure 3c**).

**Figure 3.**
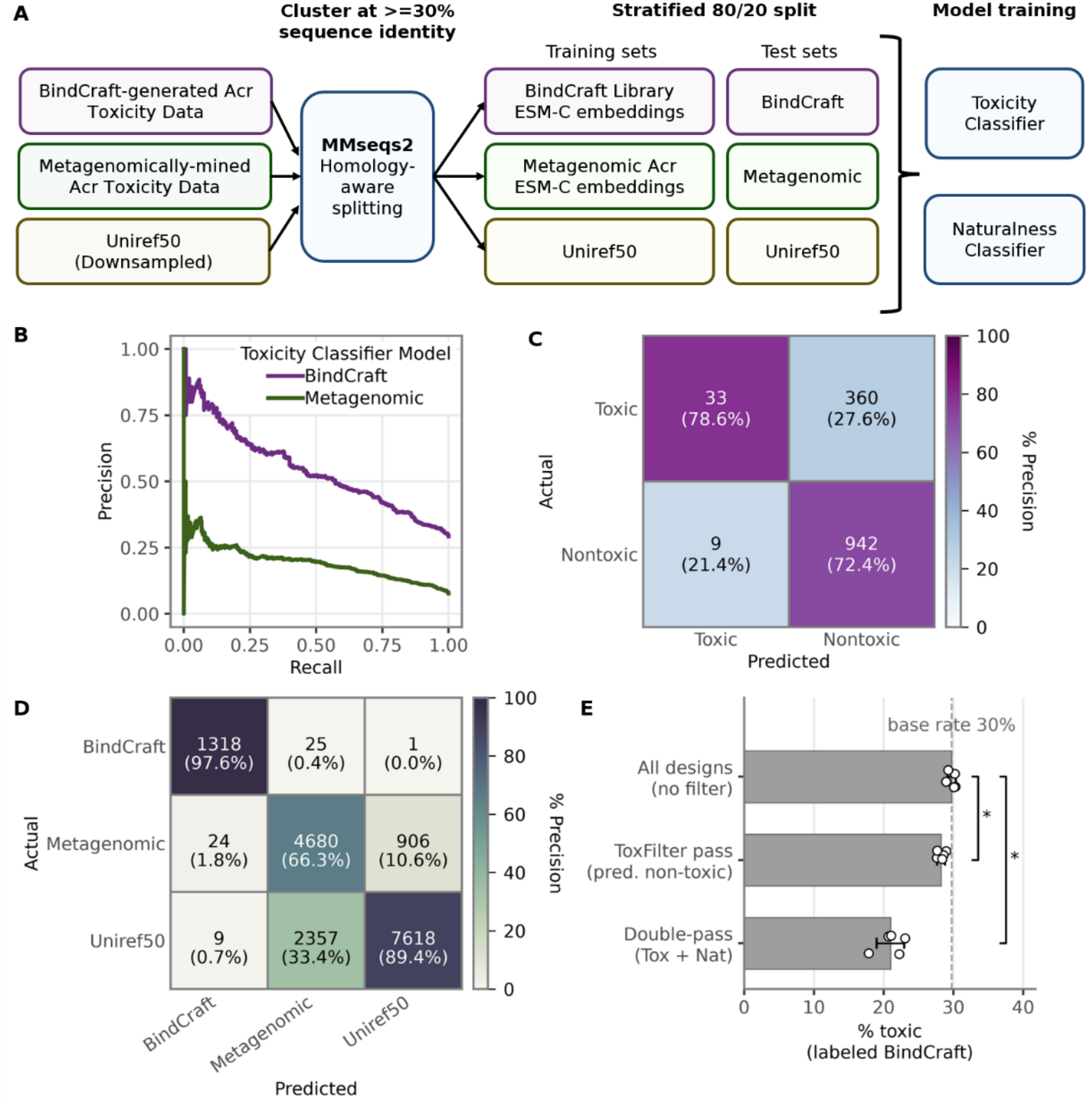
ESM-C transfer learning enables high-precision screening for toxicity and naturalness. (A) From collected NGS toxicity data, sequences were clustered with MMseqs2 at 30% sequence identity, split 8:2 into train and test groups with stratified class distribution, and encoded into ESM-C embeddings. This was repeated five times, with random seeds. (B) BindCraft toxicity prediction can be achieved with high precision. Precision-recall curves of toxicity classifiers for BindCraft- and metagenomically-mined putative CRISPR binders show substantially higher achievable precision for BindCraft-designed sequences’ toxicity classification over metagenomically-mined ones (Average Precision = 0.55 for BindCraft, 0.19 for metagenomic) for a representative held-out test set. (C) BindCraft-toxicity classifier, ToxFilter, screens toxic *de-novo* sequences. The confusion matrix of ToxFilter for BindCraft sequences on their own test data shows more than 75% precision in toxicity prediction on held-out test data. (D) Naturalness classifier, NatFilter, distinguishes *de-novo* peptides from natural ones with near-perfect performance on held-out test set. The confusion matrix demonstrates more than 97% precision in classifying *de-novo* designed binders tested in NGS assay, even at a relaxed threshold that favors metagenomic classification. For comparison, randomly downsampled UniRef50 sequences of similar length as ones in BindCraft and metagenomic libraries were included in the train and test sets. Model performance in panels B-D is for a single representative seed (seed ‘5132030’, out of five total). Other seeds perform similarly. (E) ToxFilter and NatFilter together enrich for less toxic sequences. Error bars are 95% confidence intervals. Significance was assessed by one-sided Wilcoxon tests of whether additional filters reduce toxicity prevalence (* = p < 0.05).

We trained a second ensemble classifier, NatFilter, to distinguish designed from natural-source sequences using the same sequence representations but labeling examples by source rather than toxicity. The training set combined BindCraft sequences as representatives of synthetic designs with metagenomically-mined and downsampled-UniRef50 sequences as representatives of natural sequences (**Figure 3a**, **Methods, Supplemental Table 4**). NatFilter achieved near-perfect performance (AUROC = 0.99; **Supplemental Figure 14**), indicating that sequence source was readily distinguishable within these datasets. Because BindCraft designs that clustered with natural-source sequences had a lower prevalence of toxicity (**Supplemental Figure 9**), we asked whether designs classified as natural-like by NatFilter showed a similar pattern. At the original decision threshold, too few BindCraft designs were classified as natural-like for a useful comparison, so we relaxed the threshold (**Methods**). Even then, only 2.4% of generated sequences were classified as natural-like, demonstrating a high level of precision (**Figure 3d**). Layering this relaxed NatFilter on top of the ToxFilter and ensembling across five model seeds led to the drop in toxicity prevalence from 30% for all designs to 21% (**Figure 3e**). For subsequent inference and *in-vitro* validation, we combined ToxFilter with NatFilter (at the relaxed threshold condition) and termed the dual-filter ensemble ToxSynFilter. We maintain NatFilter’s name as is instead of “SynFilter” to preserve emphasis on naturalness. ToxSynFilter serves to identify the most synthetic-like sequences that likely pose host-cell toxicity.

### ToxSynFilter predictions transfer across design pipelines and capture sequence loss in a mammalian CAR-T *de-novo* binder dataset

The broader utility of ToxSynFilter depends on whether predictions learned from a single design pipeline and bacterial host remain informative across other design methods and cellular screening contexts. We therefore evaluated ToxSynFilter predictions across multiple design pipelines, and we also compared ToxSynFilter predictions against sequence loss in a mammalian CAR-T assay.

For the cross-pipeline analysis, we applied ToxSynFilter to newly generated BindCraft, RFdiffusion3, and BoltzGen binder designs targeting the same CRISPR nucleases (**Methods, Supplemental Table 5**). In ESM-C embedding space, all three design libraries broadly separated from natural-source sequences (**Figure 4a**, **Supplemental Figure 15**), and as expected, NatFilter classified most designs as non-natural, at 96.0 ± 0.2% for BindCraft, 81.4 ± 1.5% for RFdiffusion3, and 83.6 ± 0.8% for BoltzGen, showing high precision, despite the relaxed classification threshold (**Figure 4b**). The remaining natural-like sequences contained fewer helix-promoting amino acids and instead had higher disorder-promoting glycine fractions, suggesting that NatFilter may capture secondary-structure differences for naturalness classification (**Supplemental Figure 16**). We note that ESM-C pseudo-log likelihood (PLL), previously used in some studies to assess naturalness (30), poorly distinguished BindCraft from natural-source sequences (AUROC = 0.53 versus 0.99 for NatFilter), establishing NatFilter as a separate metric from PLL (**Supplemental Figure 17**). In addition to NatFilter, we trained a separate multiclass classifier that could readily distinguish between different design pipelines (**Supplemental Figure 18**). In the following, we focus on ToxSynFilter’s NatFilter rather than the multi-classifier, for downstream analysis to evaluate how BindCraft-trained naturalness classification transfers to other design pipelines.

**Figure 4.**
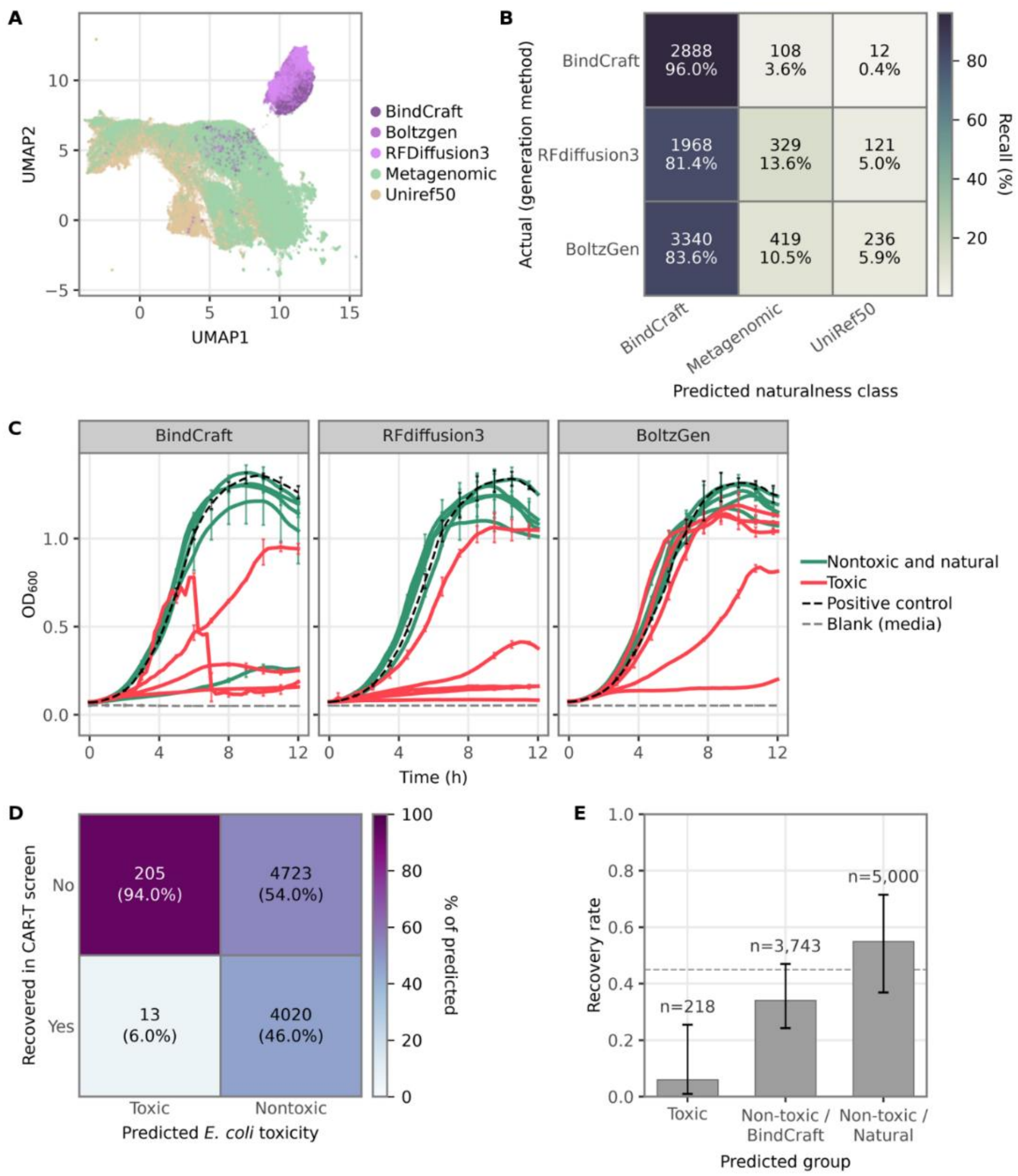
ToxSynFilter predictions transfer across popular design methods and capture sequence loss in a mammalian CAR-T *de-novo* binder dataset. (A) *De-novo* designs and natural-source sequences generally cluster away from each other with few exceptions in ESM-C embedding space. UMAP parameters contain 15 neighbors, with minimum distance of 0.1, with 2 components. (B) BindCraft-, BoltzGen-, and RFdiffusion3-designed sequences generally maintain a synthetic signature (BindCraft-like, since NatFilter was trained on BindCraft and natural sequences) when predicted for naturalness by ToxSynFilter. (C) ToxSynFilter-predicted toxic sequences show growth inhibition across design methods at varying levels. Monoculture growth curves of selected sequences for untested BindCraft (left), RFdiffusion3 (middle), and BoltzGen (right) show good performance for both BindCraft and RFdiffusion3. BoltzGen toxicity is less readily predictable, but toxic-predicted sequences are still enriched in toxicity (2/5 sequences) compared to the other group (5/5 sequences nontoxic). Error bars are standard deviations of two growth replicates from a single colony per sequence, and are plotted at each hour for simplicity. Plots shown are representative of one colony replicate out of two, and the rest are shown in the supplemental figures. (D) The *E. coli*-based BindCraft-library ToxFilter predicts non-recovered sequences from a CAR-T proliferation dataset with 94% precision. Confusion matrix for ToxFilter trained on a representative random-seeded training set (of five); models trained on other seed splits perform similarly. (E) Applying the full ToxSynFilter enriches sequence recovery in the MPNN-designed CAR-T binder dataset. Recovery rate (fraction of sequences recovered in the CAR-T screen) is shown. Dashed line, overall recovery base rate across all 8,961 sequences (45.0%). Recovery rates were 6.0% for toxic-predicted sequences, 34.1% for nontoxic BindCraft-like sequences, and 54.9% for nontoxic natural sequences. Error bars are 95% confidence intervals from a team-clustered bootstrap (see Methods).

Applying ToxSynFilter on the untested BindCraft, BoltzGen, and RFdiffusion3 designs demonstrated a clear divide in toxicity probabilities between toxic-predicted and nontoxic-and-natural-predicted sequence groups within each library (**Supplemental Figure 19**). For each pipeline, we selected five sequences from each group for monoculture validation, excluding near-duplicates (**Methods**). All four successfully cloned toxic-predicted BindCraft designs significantly impaired bacterial growth, with diverse growth kinetics; the fifth could not be recovered during cloning, presumably due to toxicity (**Figure 4c, Supplemental Figure 20, Methods**). By contrast, four of five nontoxic-and-natural-predicted BindCraft designs showed no significant growth impairment, which is consistent with the 75% precision of the filter. All five toxic-predicted RFdiffusion3 designs reduced bacterial fitness, including four designs with severe growth inhibition, whereas the nontoxic-and-natural-predicted designs were experimentally nontoxic (**Figure 4c, Supplemental Figure 21**). Among BoltzGen designs, two of five toxic predictions showed toxicity, while all five nontoxic-and-natural predictions showed no observable toxicity (**Figure 4c, Supplemental Figure 22**). These results demonstrate that ToxSynFilter can identify toxic designs beyond its training pipeline, even though performance varies across design methods.

We next examined whether bacterial toxicity predictions were associated with sequence loss in a publicly available CAR-T proliferation-based NGS dataset (10), which differed in design targets, host cells, and expression architecture (**Supplemental Figure 23a**). In this dataset, 98.9% of the non-recovered sequences (measured by having at most 24 NGS reads after 2-week proliferation) had been designed with ProteinMPNN or SolubleMPNN, and fewer than half of all MPNN designs were recovered (45%; 4,033/8,961). Because the dataset included designs generated by multiple participating teams using different methods and strategies, it provided a broad orthogonal test of whether ToxSynFilter’s predictions could transfer to a mammalian system.

Although trained on *E. coli* host toxicity, the toxicity component of ToxSynFilter identified CAR-T non-recovered MPNN designs with 94% precision (**Figure 4d**) and an AUROC and average precision of 0.77 each (**Supplemental Figure 24**). Because CAR-T recovery as defined in the original study (10) could reflect proliferation stimulated by target binding, we repeated the analysis using only control cultures lacking the target antigen (CD20) to assess binding-independent proliferation (**Supplemental Table 6**). Predictive performance remained essentially unchanged. In monoculture assays, five out of five sequences that were toxic-predicted and CAR-T non-recovered exhibited significant host toxicity in *E. coli* (**Supplemental Figure 23c, Supplemental Figure 25**). By contrast, performance on non-MPNN-designed sequences was nearly inverted, at an AUROC of 0.34 (where 0.5 is random chance; **Supplemental Figure 26**). Additionally, applying both components of ToxSynFilter increased CAR-T recovery from the 45% baseline to 55%, while only 6% of sequences predicted to be toxic (regardless of naturalness) were recovered (**Figure 4e**), demonstrating that both components of ToxSynFilter can predict sequence recovery even in a mammalian CAR-T dataset. In fact, NatFilter alone enriched for recovered MPNN designs (**Supplemental Figure 27**), a finding that suggests NatFilter could have broader utility across *de-novo* binder-design workflows.

We next investigated which sequence properties might explain why a predictor trained on bacterial host toxicity could predict sequence non-recovery in the CAR-T screen. We used SHapley Additive exPlanations (SHAP), a method that quantifies how individual input features contribute to a model’s predictions (31), to interpret ToxSynFilter’s toxicity predictions. We then linked the most influential model features with sequence-based metrics (**Methods**). Increased fractions of lysine (K) and glutamic acid (E) in each sequence were the most correlated with positive toxicity prediction and a synthetic-like signature, whereas a high arginine (R) fraction correlated with nontoxic predictions (**Supplemental Figure 28**). Although K+E content alone did not fully account for model performance (**Supplemental Figure 29**), its association with toxicity predictions suggested a potential connection to the CAR-T screen, where K+E enrichment had been strongly associated with sequence non-recovery of CAR-T expressed putative binders (10). Consistent with this connection, CAR-T sequences predicted to be *E. coli*-toxic also exhibited substantially higher K+E fractions than those predicted to be nontoxic (**Supplemental Figure 23b**). By comparison, adenine repeats, which were also associated with non-recovery in the CAR-T binder study, were only modestly predictive of toxicity in our *E. coli* BindCraft library (AUROC = 0.62; **Supplemental Figure 30**). Additional matched-composition analyses indicated that no single physical property alone explained the association between K+E enrichment and toxicity (**Supplemental Figure 31**). Although the underlying mechanism requires further investigation, K+E enrichment and R depletion are known features of low-temperature MPNN sampling (3, 5, 14), which was also used to generate our BindCraft library. Overall, these results show that ToxSynFilter can transfer beyond its training context to identify MPNN-designed sequences that could present toxicity or sequence-loss risk across design pipelines and host cell types.

### High-temperature SolubleMPNN resurfacing reduces toxicity in BindCraft designs

Given that K+E enrichment is: (i) related to increased host-toxicity prediction in our results; and (ii) a known feature of low-temperature MPNN sampling (3, 5, 14), we next investigated whether increasing the SolubleMPNN temperature at surface-exposed residues—an approach we term “resurfacing”—could reduce the toxicity of our previously NGS-depleted BindCraft designs. As a proof of concept, we selected two NGS-depleted, predicted-toxic parent sequences, generated 1,000 resurfaced sequences per temperature, per parent, across a range of SolubleMPNN temperatures (0.1–100), and evaluated them with ToxSynFilter and with BindCraft’s structural and energetic filters (**Figure 5a**, **Methods**). The parents included one strongly NGS-depleted parent (−5.34 log_2_-fold change), and one moderately NGS-depleted parent (−1.87 log_2_-fold change).

**Figure 5.**
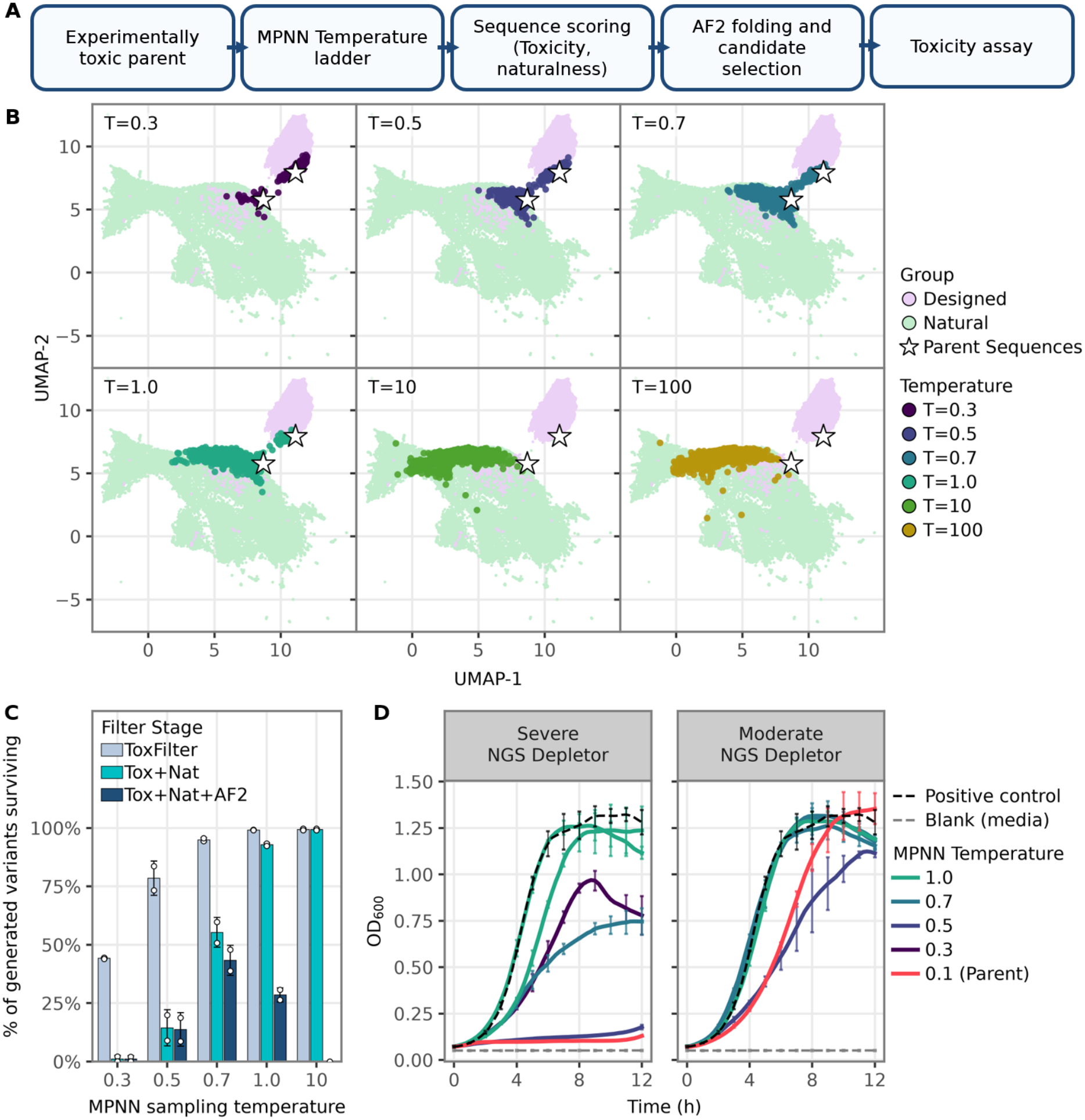
Higher SolubleMPNN temperature resurfacing combined with ToxSynFilter yields less-toxic variants of toxic sequences. (A) Schematic of the toxic sequence resurfacing pipeline. Binder candidates predicted toxic and confirmed as NGS-depleted were redesigned at non-interface residues using higher SolubleMPNN temperatures, downselected with ToxSynFilter, and run through AlphaFold2 to confirm proper folding for downstream assays. (B) Higher SolubleMPNN temperatures yield more natural-like sequences. UMAP of ESM-C embeddings across SolubleMPNN temperatures, overlaid on *de-novo* (BindCraft, RFdiffusion3, BoltzGen) and natural-source (metagenomically-mined, UniRef50) library sequences. (C) Percentage of generated variants surviving each filtration step. Across ToxFilter (toxicity only), ToxSynFilter (toxicity and naturalness), and AlphaFold2 filtration, higher temperatures yield more passing sequences. Temperatures that are too high, however, lead to loss of proper co-folding with the target protein in AlphaFold2. Error bars are standard deviations. (D) Monoculture growth curves of resurfaced sequences compared with toxic parent sequences confirm that resurfacing through the filtering strategy substantially reduces toxicity. Error bars are standard deviations of two biological replicates, each grown in triplicate.

Our resurfacing workflow was analogous to the SolubleMPNN sequence-redesign step of BindCraft, but instead of using a temperature of 0.1 as is common practice, we ran SolubleMPNN at higher temperatures on the non-interface residues of the toxic parents (**Figure 5a**, **Methods**). Increasing the temperature shifted redesigned sequences towards the natural region of ESM-C embedding space (**Figure 5b, Supplemental Figure 32**), accompanied by increased sequence diversity (**Supplemental Figure 33**). Predicted toxicity decreased and predicted naturalness increased with temperature, allowing a greater fraction of sequences to pass both components of ToxSynFilter (**Figure 5c, Supplemental Figure 33b**). However, when these sequences were further filtered by BindCraft’s AlphaFold2 (5, 32) refolding validation, resurfacing at very high SolubleMPNN temperatures yielded no designs that passed the structural filtering step (**Figure 5c**). A temperature of 0.7 yielded the highest fraction of sequences passing all filters, suggesting a likely tradeoff between reduction in potential toxicity and realistic folding and expression.

Among candidates that passed all filtering steps (including BindCraft’s energetics filtering), we selected variants from both parent backgrounds and across sampling temperatures for monoculture testing. Upon induction, the strongly depleted parent completely inhibited bacterial growth, whereas the moderately depleted parent produced a measurable growth defect, consistent with each of their NGS-depletion phenotypes, respectively. By contrast, four of five resurfaced variants per parent sequence showed significantly improved growth relative to their respective parent, with the least toxic tested variants originating from the highest-temperature conditions (**Figure 5d, Supplemental Figure 34, Supplemental Figure 35**). Together, these proof-of-concept results demonstrate that it is possible to manipulate the toxicity of *de*-*novo* designed proteins through resurfacing, by altering SolubleMPNN sampling temperatures.

## Discussion

In this study, we have developed ToxSynFilter to identify potentially host-toxic *de-novo* designed putative binders before synthesis and functional screening. Despite being trained on BindCraft-generated sequences, ToxSynFilter has parsed toxic designs from a set created by RFdiffusion3 and BoltzGen. Predicted-toxic RFdiffusion3 designs show growth defects more often than BoltzGen designs do, which may partly reflect the shared use of MPNN redesign in our RFdiffusion3 and BindCraft pipelines. Even so, the filter also identifies toxic BoltzIF-generated candidates, extending its relevance to a distinct inverse-folding model. BoltzIF resembles SolubleMPNN in architecture, and both models emphasize soluble protein structures during training, so the two may share sequence biases (6), although larger experimental comparisons are needed to evaluate this possibility.

ToxSynFilter performs well across diverse data sets, in that it can predict non-recovery among ProteinMPNN-designed binders in an independent mammalian CAR-T dataset. The CAR-T binder design study suggested that sequence loss during screening was in part due to K+E enrichment, a finding we confirm here for *de-novo* designed bacterial proteins. A large-scale *de-novo* validation study by Proteina-Complexa also linked high K+E content to sequence dropouts from their input phage pool (11), potentially suggesting a conserved axis of sequence attrition across functional assays. However, K+E content by itself does not fully explain the mechanisms behind toxicity and naturalness. For example, while K+E content shows correlation with toxicity (**Supplemental Figure 17**) and ToxSynFilter model predictions (**Supplemental Figure 23**, **Supplemental Figure 28**), further analysis suggests that the models have learned more than simple K+E prevalence to distinguish naturalness and toxicity (**Supplemental Figure 29**). In addition, simple protein and DNA-level physicochemical descriptors such as charge, helix propensity, and adenosine content do not fully explain toxicity’s connection to K+E (**Supplemental Figure 30**, **Supplemental Figure 31**).

These findings motivate a broader consideration of sequence properties, specifically naturalness. We have demonstrated that natural-like BindCraft designs are less toxic than synthetic-like designs (**Supplemental Figure 9**), and that NatFilter further enriches for less-toxic sequences against *E. coli* (**Figure 3e**) and for sequences recovered in the CAR-T screen (**Figure 4e**). A possible explanation for lower toxicity in more natural-like designs is that *de-novo* design and natural selection pressure (host burden) place different constraints on possible protein sequence combinations, and that NatFilter is able to learn sequence differences stemming from different constraints. For example, the “first, do no harm” hypothesis proposes that cellular tolerance influences which protein-coding genes become established from previously noncoding regions (33, 34). A study of random peptides expressed in *E. coli* has associated disorder-promoting amino-acid composition and higher predicted disorder with more benign fitness effects (33), suggesting that intrinsic disorder might help with cellular tolerance. Another example includes selection against aggregation and nonfunctional interactions, which also influences natural protein evolution (35, 36). In *E. coli*, more abundant proteins tend to have less interaction-prone surfaces than less abundant proteins do, due to higher chances of encountering cellular components (35).

*De-novo* protein design approaches do not readily incorporate constraints related to host burden; instead they are often constrained to generate stably-folding putative binders evaluated on structural binding plausibility and energetics (5, 6). Although the training data for backbone generation and inverse folding include natural sequences from the Protein Data Bank (PDB), and thus the models contain evolutionary information (5, 6, 14), the PDB is only a subset of a broader sequence space in nature. In addition, even compared to the PDB, *de-novo* designs exhibit secondary-structure biases: α-helixes are consistently favored among *de-novo* designed proteins as stored in the Protein Design Archive (PDA), with high K+E fraction prevalence, although more recent design trends have been showing higher sequence diversity (37). Our designs similarly are biased toward helical structures and helix-promoting sequences. NatFilter predicts generated sequences with fewer α-helix-related features as natural-like (**Supplemental Figure 16**), which might be capturing, in part, the structural differences between *de-novo* and natural proteins. We have not established a direct correlation between helicity and toxicity; further efforts will be needed to better identify their relationship, if any exists. For example, BindCraft (5) allows generation of proteins with more diverse secondary structures. A selected library of proteins with more diverse secondary structures can be tested for their toxicity, to investigate whether less helical structures favor host fitness.

Another constraint applied to our BindCraft designs was soluble expression (via SolubleMPNN) (14). Solubility likewise does not guarantee cellular compatibility: even a soluble, high-affinity binder could engage in unintended interactions if it accumulates at sufficiently high concentrations (35, 36). These interactions could contribute to toxicity and cause such binders to be screened out in functional *in-vivo* assays. Under this hypothesis, lower expression could reduce host burden, perhaps at the cost of functional-assay signals. Joint measurements of protein abundance, binding, and host growth will be needed to evaluate this potential relationship.

Finally, capitalizing on the fact that a low ProteinMPNN/SolubleMPNN temperature is related to low-diversity toxic sequences, we have demonstrated a proof of concept for reducing toxicity through sequence resurfacing. By redesigning non-interface residues at higher SolubleMPNN temperatures and applying ToxSynFilter alongside structural filters, we have generated variants of toxic BindCraft designs with lower phenotypic toxicity in monoculture. The generality of this strategy likely depends on the originating pipeline: in the Proteina-Complexa benchmark, SolubleMPNN redesign raises the aggregate hit rate of BoltzGen designs but lowers that of Proteina-Complexa’s jointly generated sequences (11). Higher-temperature sampling followed by toxicity filtering is therefore most likely to help in workflows where MPNN redesign already improves experimental success. However, ToxSynFilter can still be applied to designs generated by joint sequence-structure models (11) to inform sequence selection.

Several limitations should guide the use of this model. ToxSynFilter evaluates predicted toxicity and sequence naturalness; it does not directly assess expression, solubility, folding, binding, or function. Nevertheless, none of the in-house functional binders show significant NGS-depletion, and only one shows a mild growth burden in monoculture (**Supplemental Table 2**, **Supplemental Figure 8**), indicating that functional activity can coexist with low host burden. ToxFilter’s ability to correctly classify these sequences further suggests that toxicity filtering could retain functional candidates while removing burdensome designs, although this observation is based on a limited post-hoc analysis.

Solubility and folding should still be considered when selecting ProteinMPNN or SolubleMPNN sampling temperatures, as reducing toxicity through higher-temperature sampling may involve tradeoffs with soluble binder expression. SolubleMPNN’s training on soluble protein structures (14) provides useful sequence preferences for binder design, whereas excessively high temperatures may introduce residue choices that compromise folding, solubility, or expression. Our computational results partly support this expectation: none of the sequences generated at temperatures of 10 or higher passed our downstream AF2 structural filters (**Figure 5c**), and prospective studies measuring host burden, soluble expression, and binding will be needed to identify an appropriate balance. For users retaining the low-temperature settings of existing pipelines, the ToxFilter component can be applied independently as a pre-synthesis screen alongside structural and interface criteria, with the strongest evidence currently applying to MPNN-designed miniproteins approximately 70–140 amino acids in length.

For users who wish to select designs that more closely resemble natural miniproteins, NatFilter is available as a part of ToxSynFilter. However, using NatFilter as a pass/fail filter removes up to 98% of low-temperature designs, even at the relaxed threshold (**Figure 3d**). Users can instead use its naturalness scores to rank candidates, prioritizing those with higher naturalness probabilities without automatically excluding the others. This gives users flexibility to choose how strongly to favor naturalness while retaining enough designs for testing.

Together, our findings highlight host toxicity as a potential bottleneck in *de-novo* sequence design and showcase strategies to predict and reduce host toxicity. ToxSynFilter is capable of predicting across different design tools and different hosts. A broader consideration of toxicity and naturalness is required to improve *de-novo* protein designs, and ToxSynFilter provides a practical means to incorporate these properties into design campaigns.

## Materials and Methods

### General considerations

Pooled toxicity screening and monoculture growth assays were performed in *Escherichia coli* BL21(DE3) at 37 °C using matched induced and uninduced cultures. Claude Opus 5 was used for coding assistance, and its outputs were critically reviewed, verified, and edited by the authors. Detailed experimental and computational procedures are provided in **Supplemental Methods**.

### *De-novo* design models used

We designed *de-novo* binders using trimmed PDB structures of the target nucleases for RFdiffusion3 (7) and BindCraft (5), and untrimmed structures for BoltzGen (6). For RFdiffusion3 backbones, we used ProteinMPNN (3) for sequence design and Rosetta FastRelax (13) for structural refinement, then predicted binder–target complexes with AlphaFold2 (32) and scored their interfaces. BindCraft and BoltzGen integrate sequence design, structure prediction, and interface scoring (5, 6). BindCraft uses SolubleMPNN for sequence redesign, a ProteinMPNN variant trained after excluding PDB entries annotated as transmembrane (14), whereas BoltzGen uses BoltzIF (6). We applied default filters to BoltzGen designs and varied the filter settings for BindCraft designs (**Supplemental Methods S1–S2**).

### Sequence library preparation and expression constructs

We prepared a BindCraft-designed library of 7,334 putative CRISPR binders and a library of 30,068 metagenomically-mined putative anti-CRISPRs derived from Wandera *et al.* (28) and Gussow *et al.* (38). Metagenomic sequences were selected for predicted activity against type II or V CRISPR-Cas systems, filtered by length and redundancy, and CD-hit (39) clustered before synthesis. Sequences were codon-optimized using DNAChisel (40) for *E. coli* and cloned via AarI Golden-Gate cloning into a pre-established, doxycycline-inducible pTarget expression vector (41, 42). Metagenomic library generation, sequence processing, strains, and cloning are described in **Supplemental Methods S3–S4**.

### Pooled toxicity screening and label assignment

Each pooled library was transformed into the host strain and assayed in three independent biological replicates. Induced cultures contained 100 ng/mL doxycycline; matched uninduced cultures lacked doxycycline. Both conditions contained 50 µg/mL kanamycin and 0.5 mM IPTG. Cultures were maintained in logarithmic growth. Samples were collected at generations 0, 10, and 14 for uninduced cultures and generations 10 and 14 for induced cultures, and inserts were amplified and sequenced using paired-end 150-bp Illumina reads. Design-level read counts were trimmed using Cutadapt (43), aligned with Minimap2 (44), processed with Samtools (45), and analyzed with DESeq2 (46) with “apeglm” shrinkage (47), accounting for biological replicate and experimental group. The primary toxicity comparison was induced-versus-uninduced abundance at growth-generation 14. Designs with a DESeq2 base mean below 5 were excluded. Remaining designs were labeled toxic when the apeglm-shrunken log_2_-fold change was ≤ −1 and the Benjamini–Hochberg-adjusted p-value was < 0.05. Negative fold changes indicated induction-associated depletion, interpreted as an expression-associated growth burden. Detailed protocols and read processing are provided in **Supplemental Methods S5–S6**.

### Monoculture and cell free validation

Individual designs were expressed, and growth was monitored by OD600 every 15 min in matched induced and uninduced cultures for 12 hours. Designs used to compare pooled depletion with monoculture growth were selected across the observed depletion range. Untested generative designs were ranked by mean predicted toxicity score within their prediction groups, with redundant variants from the same BindCraft trajectory removed.

For cell-free validation, putative anti-CRISPRs were expressed using PURExpress and added to bacterial crude lysate-based (26) GFP reporter reactions lacking nuclease and guide RNA. Designs were classified as inhibitory in this assay when endpoint GFP fluorescence was < 50% of the control lacking anti-CRISPR expression product. Detailed validation protocols are provided in **Supplemental Methods S7–S8**.

### Sequence representations and dataset partitioning

Protein sequences were represented by 960-dimensional mean-pooled residue embeddings from the 300-million-parameter ESM-C model (29), excluding beginning- and end-of-sequence tokens, similar to previous work (48). For dataset partitioning, sequences from both experimental libraries and a length-matched UniRef50 control set (49) were jointly clustered using MMseqs2 (50) at 30% sequence identity and ≥ 80% bidirectional coverage. Cluster-aware 80/20 training/test partitions were stratified by sequence source and toxicity label and repeated across five seeds. Four functional BindCraft anti-CRISPRs and their cluster neighbors were held out separately. Embedding and partitioning procedures are detailed in **Supplemental Methods S9–S10**.

### Classifier training and ensemble filtering

PCA transformation and model training were conducted using the scikit-learn library (51). ToxFilter models were trained separately for the BindCraft and metagenomic libraries. Model selection used stratified, grouped five-fold cross-validation, grouping by sequence cluster and optimizing average precision across varying PCA dimensions and six classifier families. Decision thresholds for downstream inference were determined from out-of-fold training predictions, selected for values that yielded: 75% precision for BindCraft models, and maximum Matthews correlation coefficient for metagenomic models. Selected models were evaluated on held-out test sets.

NatFilter uses an RBF support vector machine with 20 PCA components to classify sequences by source: BindCraft, metagenomic, or UniRef50. A relaxed decision threshold identified natural-like designs. ToxSynFilter combined five-seed ToxFilter and NatFilter ensembles. Unless otherwise specified, passing the filter required unanimous nontoxic predictions and unanimous natural-like predictions; predicted-toxic comparison groups required unanimous toxic predictions. Model grids, decision rules, and exceptions are described in **Supplemental Methods S11–S12**.

### Transfer to the CAR T dataset

Transfer was evaluated using a published CAR-T proliferation dataset (10), separately analyzing ProteinMPNN/SolubleMPNN-designed and non-MPNN-designed sequences. Sequence recovery in the source dataset was defined as: recovered when represented by at least 25 NGS reads in all six samples collected after the two-week proliferation assay (triplicate CD20-positive target-cell cocultures and triplicate CD20-negative control cultures, adding up to six total); non-recovered otherwise. Thus, CAR-T non-recovery was not based on magnitude of depletion, but rather by a hard cutoff of raw read count for either experimental condition. An additional analysis was conducted on the triplicate CD20-negative control cultures under the same 25 NGS threshold condition, which only removed 74 sequences from the original non-recovered sequence set.

ToxFilter and NatFilter were evaluated separately and in combination. Five predicted-toxic and five predicted-nontoxic designs were selected for *E. coli* monoculture testing using the criteria in **Supplemental Methods S13**. For the MPNN subset, recovery differences among filter-defined groups were evaluated using 5,000 bootstrap resamples of whole design teams to account for within-team dependence.

### Model interpretation and visualization

SHAP values identified influential PCA components, which were related to sequence-level physicochemical properties using Spearman correlations. K+E composition was compared between CAR-T prediction groups using two-sided Mann–Whitney–Wilcoxon tests. Embeddings were visualized using PCA or UMAP. Analysis settings are provided in **Supplemental Methods S14**.

### Resurfacing of toxic designs

A subset of experimentally toxic BindCraft designs flagged by ToxSynFilter were redesigned with SolubleMPNN while holding target-interface residues fixed. For each of two parents, 1,000 variants were generated at each of six sampling temperatures spanning 0.3–100. Variants were screened for unanimous nontoxic and natural-like predictions, followed by AlphaFold2 assessment and BindCraft structural and interface filters. Ten variants, five per parent, were selected across sampling temperatures using low mean predicted toxicity scores and tested in monoculture. Parent selection, sequence-space controls, redesign settings, and filtering criteria are provided in **Supplemental Methods S15**.

## Acknowledgments

This material is based upon work supported by the Defense Advanced Research Projects Agency (DARPA) under Agreement No. HR00112590140 (to A.E.E., C.O.W., K.F., and I.J.F.) and by the Welch Foundation (F-1808, to I.J.F.). C.O.W. also acknowledges support from the Blumberg Centennial Professorship in Molecular Evolution. Any opinions, findings, conclusions, or recommendations expressed in this material are those of the author(s) and do not necessarily reflect the views of the Defense Advanced Research Projects Agency (DARPA). Computational analyses and model training were performed using the Biomedical Research Computing Facility at UT Austin, Center for Biomedical Research Support (RRID#: SCR_021979). Generation of *de-novo* designed putative binders utilized the Texas Advanced Computing Center (TACC) at The University of Texas at Austin, the Delta advanced computing and data resource (National Science Foundation award OAC 2005572), and the NVIDIA Academic Grant Program using NVIDIA A100 GPUs on NVIDIA Brev. We thank Clayton Kosonocky for discussions about ProteinMPNN sequence bias and Luiz Vieira for discussions about ESM-C transfer learning. Approved for public release; distribution is unlimited.

## Author contributions

D.H.C., H.Z., C.O.W. designed research; D.H.C., H.Z., A.E.-G., M.L.H., D.-W.K., P.C., S.K., D.W., V.R.I., K.E., C.-H.M performed research; D.H.C., H.Z., A.E.-G., M.L.H., S.K., D.-W.K., P.C. contributed new reagents or analytic tools; D.H.C. analyzed data; D.H.C., C.O.W., A.E.E., I.J.F., K.E., M.L.H. wrote the paper.

## Data and Software Availability

Pretraining data has been deposited on Zenodo, with DOI: 10.5281/zenodo.21842544. Instructions, scripts, and ToxSynFilter (ToxFilter and NatFilter) models are available on the GitHub repository: https://github.com/wilkelab/ToxSynFilter.

## References

1. J. A. Ruffolo et al., Design of highly functional genome editors by modelling CRISPR–Cas sequences. Nature 645, 518–525 (2025).

2. A. H.-W. Yeh et al., De novo design of luciferases using deep learning. Nature 614, 774–780 (2023).

3. J. Dauparas et al., Robust deep learning–based protein sequence design using ProteinMPNN. Science 378, 49–56 (2022).

4. J. L. Watson et al., De novo design of protein structure and function with RFdiffusion. Nature 620, 1089–1100 (2023).

5. M. Pacesa et al., One-shot design of functional protein binders with BindCraft. Nature 646, 483–492 (2025).

6. H. Stark et al., Boltzgen: Toward universal binder design. BioRxiv (2025).

7. J. Butcher, et al., De novo design of all-atom biomolecular interactions with rfdiffusion3. bioRxiv (2025).

8. S. Vázquez Torres et al., De novo design of high-affinity binders of bioactive helical peptides. Nature 626, 435–442 (2024).

9. A. Chow et al., Sequence and structural determinants of efficacious de novo chimaeric antigen receptors. Nature Biomedical Engineering 10.1038/s41551-026-01790-9 (2026).

10. C. W. Kosonocky et al., Validation and analysis of 12,000 AI-driven CAR-T designs in the Bits to Binders competitions. bioRxiv (2026).

11. K. Didi et al., Latent Generative Search unlocks de novo Design of Untapped Biomolecular Interactions at Scale, 2026. *URL:* https://research.nvidia.com/labs/genair/proteina-complexa/assets/proteina_complexa_validation.pdf. Accessed (2026).

12. L. Cao et al., Design of protein-binding proteins from the target structure alone. Nature 605, 551–560 (2022).

13. N. R. Bennett et al., Improving de novo protein binder design with deep learning. Nature Communications 14, 2625 (2023).

14. C. A. Goverde et al., Computational design of soluble and functional membrane protein analogues. Nature 631, 449–458 (2024).

15. F. Ceroni, R. Algar, G.-B. Stan, T. Ellis, Quantifying cellular capacity identifies gene expression designs with reduced burden. Nature methods 12, 415–418 (2015).

16. M. Scott, C. W. Gunderson, E. M. Mateescu, Z. Zhang, T. Hwa, Interdependence of Cell Growth and Gene Expression: Origins and Consequences. Science 330, 1099–1102 (2010).

17. G. P. Singh, D. Dash, Electrostatic mis-interactions cause overexpression toxicity of proteins in E. coli. PLoS One 8, e64893 (2013).

18. S. Bhattacharyya et al., Transient protein-protein interactions perturb E. coli metabolome and cause gene dosage toxicity. eLife 5, e20309 (2016).

19. D. Gialama et al., Development of Escherichia coli Strains That Withstand Membrane Protein-Induced Toxicity and Achieve High-Level Recombinant Membrane Protein Production. ACS Synthetic Biology 6, 284–300 (2016).

20. W. W. K. Mok, N. H. Patel, Y. Li, Decoding Toxicity: DEDUCING THE SEQUENCE REQUIREMENTS OF IbsC, A TYPE I TOXIN IN ESCHERICHIA COLI*. Journal of Biological Chemistry 285, 41627–41636 (2010).

21. F. Gubellini et al., Physiological Response to Membrane Protein Overexpression in E. coli*. Molecular & Cellular Proteomics 10, M111.007930 (2011).

22. N. G. Bednarska, J. Schymkowitz, F. Rousseau, J. Van Eldere, Protein aggregation in bacteria: the thin boundary between functionality and toxicity. Microbiology 159, 1795–1806 (2013).

23. L. Molina-García et al., Outlining Core Pathways of Amyloid Toxicity in Bacteria with the RepA-WH1 Prionoid. Frontiers in Microbiology **Volume** 8-2017 (2017).

24. G. Invernizzi et al., The Relationship between Aggregation and Toxicity of Polyglutamine-Containing Ataxin-3 in the Intracellular Environment of Escherichia coli. PLOS ONE 7, e51890 (2012).

25. N. Radde et al., Measuring the burden of hundreds of BioBricks defines an evolutionary limit on constructability in synthetic biology. Nature Communications 15, 6242 (2024).

26. A. D. Silverman, N. Kelley-Loughnane, J. B. Lucks, M. C. Jewett, Deconstructing Cell-Free Extract Preparation for in Vitro Activation of Transcriptional Genetic Circuitry. ACS Synthetic Biology 8, 403–414 (2018).

27. G. M. Landwehr et al., Accelerated enzyme engineering by machine-learning guided cell-free expression. Nature Communications 16, 865 (2025).

28. K. G. Wandera et al., Anti-CRISPR prediction using deep learning reveals an inhibitor of Cas13b nucleases. Molecular cell 82, 2714–2726. e2714 (2022).

29. S. Candido et al., Language modeling materializes a world model of protein biology. bioRxiv, 2026.06.03.729735 (2026).

30. T.-S. Cotet, et al., Crowdsourced protein design: Lessons from the adaptyv egfr binder competition. bioRxiv, 2025.04.17.648362 (2025).

31. S. M. Lundberg, S.-I. Lee, A unified approach to interpreting model predictions. Advances in neural information processing systems 30 (2017).

32. J. Jumper et al., Highly accurate protein structure prediction with AlphaFold. Nature 596, 583–589 (2021).

33. L. J. Kosinski, N. R. Aviles, K. Gomez, J. Masel, Random Peptides Rich in Small and Disorder-Promoting Amino Acids Are Less Likely to Be Harmful. Genome Biology and Evolution 14 (2022).

34. B. A. Wilson, S. G. Foy, R. Neme, J. Masel, Young genes are highly disordered as predicted by the preadaptation hypothesis of de novo gene birth. Nature ecology & evolution 1, 0146 (2017).

35. E. D. Levy, S. De, S. A. Teichmann, Cellular crowding imposes global constraints on the chemistry and evolution of proteomes. Proc Natl Acad Sci U S A 109, 20461–20466 (2012).

36. J.-R. Yang, B.-Y. Liao, S.-M. Zhuang, J. Zhang, Protein misinteraction avoidance causes highly expressed proteins to evolve slowly. Proceedings of the National Academy of Sciences 109, E831–E840 (2012).

37. M. Chronowska, M. J. Stam, D. N. Woolfson, L. F. Di Costanzo, C. W. Wood, The Protein Design Archive (PDA): insights from 40 years of protein design. Nat Biotechnol 43, 669–671 (2025).

38. A. B. Gussow et al., Machine-learning approach expands the repertoire of anti-CRISPR protein families. Nature communications 11, 3784 (2020).

39. L. Fu, B. Niu, Z. Zhu, S. Wu, W. Li, CD-HIT: accelerated for clustering the next-generation sequencing data. Bioinformatics 28, 3150–3152 (2012).

40. V. Zulkower, S. Rosser, DNA Chisel, a versatile sequence optimizer. Bioinformatics 36, 4508–4509 (2020).

41. K. J. Forsberg et al., Functional metagenomics-guided discovery of potent Cas9 inhibitors in the human microbiome. eLife 8, e46540 (2019).

42. K. J. Forsberg et al., The novel anti-CRISPR AcrIIA22 relieves DNA torsion in target plasmids and impairs SpyCas9 activity. PLOS Biology 19, e3001428 (2021).

43. M. Martin (2011) Cutadapt removes adapter sequences from highthroughput sequencing reads. EMBnet J 17 (1): 10–12.

44. H. Li, Minimap2: pairwise alignment for nucleotide sequences. Bioinformatics 34, 3094–3100 (2018).

45. P. Danecek et al., Twelve years of SAMtools and BCFtools. Gigascience 10, giab008 (2021).

46. M. I. Love, W. Huber, S. Anders, Moderated estimation of fold change and dispersion for RNA-seq data with DESeq2. Genome biology 15, 550 (2014).

47. A. Zhu, J. G. Ibrahim, M. I. Love, Heavy-tailed prior distributions for sequence count data: removing the noise and preserving large differences. Bioinformatics 35, 2084–2092 (2019).

48. L. C. Vieira, M. L. Handojo, C. O. Wilke, Medium-sized protein language models perform well at transfer learning on realistic datasets. Scientific Reports 15, 21400 (2025).

49. B. E. Suzek et al., UniRef clusters: a comprehensive and scalable alternative for improving sequence similarity searches. Bioinformatics 31, 926–932 (2015).

50. M. Steinegger, J. Söding, MMseqs2 enables sensitive protein sequence searching for the analysis of massive data sets. Nature biotechnology 35, 1026–1028 (2017).

51. F. Pedregosa et al., Scikit-learn: Machine learning in Python. the Journal of Machine Learning Research 12, 2825–2830 (2011).

