## Supplemental Information for "Designing *de-novo* proteins with low host-cell toxicity through protein language model screening"

[a]Department of Molecular Biosciences, The University of Texas at Austin, Austin, TX, USA. [b]Department of Microbiology, The University of Texas Southwestern Medical Center, Dallas, TX, USA. [c]Department of Integrative Biology, The University of Texas at Austin, Austin, TX, USA. [d]Bioinformatics Consulting Group, The University of Texas at Austin, Austin, TX, USA. [e]Center for Systems and Synthetic Biology, The University of Texas at Austin, Austin, TX, USA.


#### Supplemental Methods

##### S1. BindCraft library design

For the initial 7,334-sequence BindCraft-generated library, multiple members of our team designed sequences against various nucleases, which were truncated into different regions of varying lengths due to limitations of co-folding throughput (a practice highly recommended by the BindCraft authors). Target nucleases are shown in **Supplemental Table 1**. The library consists of designed putative binders that underwent diverse filtering strategies in BindCraft, and all available filters were eventually used except for the no-filtering condition (“no_filters.json”). For advanced settings, “default_4stage_multimer,” “default_4stage_multimer_flexible_hardtarget,” and customized versions of the default tweaking additional settings such as interface flexibility and helicity weights were utilized. The type of design settings within BindCraft did not have any significant effect on observed NGS toxicity trends. For each design trajectory yielding two or more MPNN sequence variants, we selected the two variants with the highest average ipTM scores reported in final_design_stats.csv for gene synthesis.

##### S2. Independent generative libraries

To compare ToxSynFilter predictions on various *de-novo* design tools, we utilized three pre-existing in-house libraries that were each designed by BindCraft, RFdiffusion3, and BoltzGen, respectively, against a subset of the target nucleases (**Supplemental Table 5**). BindCraft binders were generated using the following parameters:

> default_4stage_multimer with "weights_helicity": -1.0, "mpnn_fix_interface": false relaxed_filters, lengths: [70,140].

For RFdiffusion, we used the same trimmed target PDB structures fed into BindCraft. 5,000 sequences were generated per target, with lengths [70,140]. Settings used were:

> “dialect": 2
>
> "infer_ori_strategy": "hotspots"
>
> “is_non_loopy": true
>
> inference_sampler.step_scale=3 (defaults to 1.5)
>
> sampler.gamma_0=0.2 (defaults to 0.6)

The last three configurations were strongly recommended for binder generation according to the RFdiffusion3 GitHub.

Generated binders were inverse-folded with ProteinMPNN (with fast relax) and scored using AF2 from the pipeline from dl_binder_design (from the original RFdiffusion pipeline). Binder sequences were then downsampled with the following strategy:

PAE interaction score < 10

Shannon Entropy > 3

Sequence does not contain homopolymer runs of 4 amino acids or longer.

The PAE interaction score was based on a recommendation of the original RFdiffusion pipeline, where scores over 10 likely do not work experimentally (1). Shannon entropy filtering was added based on findings from the CAR-T competition (2), where they found that a value under 3 typically were not recovered experimentally.

The BoltzGen model did not need any trimming of the PDB. Therefore, the full nuclease structure was used to design binders, also with lengths of 70 to 140. Hotspot residues were defined the same as the other two methods, and 10,000 sequences were designed per target. BoltzGen’s default filters were then used downstream for downselection.

#### S3. Metagenomic library preparation

The metagenomic library was prepared from data in Wandera et al.(3). In their study, a deep learning model predicted millions of putative anti-CRISPR sequences from the genomes of bacteria, phages, and other mobile genetic elements. We downloaded **Table S3** from this manuscript, which indicated the union of these authors’ predictions with those of another recent manuscript (4). We then filtered these ~2 million sequences for those predicted to inhibit type II and type V (Cas9 and Cas12) CRISPR-Cas systems, which were related to the nucleases the BindCraft library was designed against. We obtained just under 300,000 sequences, which were then further filtered by redundancy, size (between 67 to 150 amino acids), and then CD-hit (5) clustered. Final cluster representatives were 31,260 sequences; to avoid cost thresholds for synthesis purposes at Twist, we downsampled to 30,068 sequences for synthesis.

#### S4. Strains, media, and expression constructs

For plasmid construction and maintenance, *Escherichia coli* (*E. coli*) NEB 5-alpha was cultured in lysogeny broth (LB) medium, which contained 10 g/L tryptone, 5 g/L yeast extract, and 10 g/L NaCl, at 37 °C with agitation at 225 rpm. When necessary, cultures were supplemented with 50 µg/mL kanamycin for plasmid selection, in addition to 0.5 mM IPTG (Isopropyl β-D-1-thiogalactopyranoside) to maintain repression of gene expression specifically for the PLlacO-regulated pTarget vector. *E. coli* strain BL21(DE3) was obtained from NEB (Ipswich, Massachusetts). *E. coli* STBL3 strain was utilized by Twist Biosciences. Any transformed *E. coli* plasmid strains were kept in 25% total glycerol at -80°C and plated on kanamycin-infused LB plates (50 µg/mL).

#### Reverse translation and codon optimization

Each protein sequence ordered and cloned into plasmids in this study was reverse-translated and codon-optimized for *Escherichia coli* with DNAChisel (v3.2.16) (6), maximizing *E. coli* codon usage subject to hard constraints of exact translation, no rare codons (relative frequency < 0.2), no AarI/PaqCI site (CACCTGC), and no homopolymer runs of ≥5 A or T; the start codon for each sequence was supplied by the vector/adapter flanks. Wherever sequences already started with a Methionine (ATG start codon), sequences were ordered without one so that M was not duplicated.

#### Pooled library cloning

The same pTarget-GFP plasmid utilized in prior studies served as the backbone for our study (7, 8). Briefly, the plasmid was constructed by inserting the tetR gene, which is expressed under the control of the PLlacO promoter, into the pZE21-GFP plasmid. GFP-encoding DNA was swapped with putative anti-CRISPR-encoding gene fragments via AarI-mediated Golden Gate assembly. DH10B cells were transformed with the library and miniprepped to yield a final pooled library for both BindCraft and metagenomically-derived sequences.

#### Individual construct preparation

Designs that were selected for monoculture toxicity evaluation were ordered separately from Twist Biosciences as clonal genes (using STBL3 cell lines) or as gene fragments (which were later transformed inside NEB-5alpha cells). For gene fragments, sequences were cloned into the pTarget plasmid via AarI-mediated Golden Gate assembly. Post-Golden Gate, *E. coli* NEB-5alpha cells were transformed with the reaction product and grown overnight on LB plates supplemented with 50 µg/mL kanamycin. Colonies were selected and screened by NGS to ensure correct insertion before plasmid purification and further transforming into *E. coli* BL21(DE3) for monoculture toxicity assays. One clonal gene of a BindCraft-designed predicted-toxic sequence failed to be cloned into the STBL3 cell line, presumably due to toxicity.

#### S5. Pooled toxicity assay

Each putative anti-CRISPR plasmid library was transformed into electrocompetent BL21(DE3) *E. coli* by electroporation. For each biological replicate, 100 ng of pooled plasmid library was electroporated with the “Ec1” preset into 40 µL of cells using 0.1 cm cuvettes, with three parallel electroporations pooled to maintain library coverage. Cells were recovered in SOC medium for 2 h at 37 °C with shaking, then transferred into LB medium containing 50 µg/mL kanamycin and 0.5 mM IPTG. Three independent biological replicates were prepared, leading to a total of nine electroporations performed per library (BindCraft or Metagenomically-derived).

Recovered cultures were grown overnight at 18 °C with shaking to maintain the pooled library prior to toxicity evaluation. The next day, cultures were diluted to a starting OD600 of 0.02 into either uninduced or induced medium. Both conditions contained LB, 50 µg/mL kanamycin, and 0.5 mM IPTG. The induced condition additionally contained doxycycline at a final concentration of 100 ng/mL.

Cultures were grown at 37 °C with shaking and maintained in logarithmic growth by dilution whenever cultures reached approximately OD600 = 0.3. Growth generations were estimated from the change in OD600 between dilutions, and cultures were regrown to maintain logarithmic growth until the desired cumulative generation numbers were reached. Cell pellets were collected for plasmid recovery and sequencing at generation 0, 10, and 14 for the uninduced condition, and at generation 10 and 14 for the induced condition. For each collected sample, 3 mL of culture was pelleted and stored at −80 °C prior to plasmid extraction, PCR amplification, and next-generation sequencing.

Using primers containing P5/P7 flow-cell adapters and sample-specific i5/i7 indices (based on TruSeq barcodes), we PCR amplified the inserts to prepare a pooled NGS library of each of the samples in different growth conditions and replicates. The pooled library was sequenced on an Illumina NextSeq 2000 using paired-end 150 bp reads.

#### S6. Read processing and toxicity label assignment

Sequencing reads were first assessed using FastQC to verify sequencing quality. Constant flanking regions and adapter sequences were trimmed using Cutadapt (9) and reads shorter than 60 bp after trimming were discarded. Trimmed paired-end reads were aligned to a reference FASTA containing the expected designed DNA insert sequences using minimap2 (10) with the short-read preset. Alignments were processed using samtools (11), and reads mapping to each design ID were counted to generate a design-by-sample count matrix. Following transformation, 7,286 BindCraft and 28,812 metagenomic sequences were recovered at the assay starting point, with comparable read-count distributions (**Results**, **Supplemental Figure 1**) and biological-replicate correlations exceeding 0.8 (both Spearman and Pearson; **Results**, **Supplemental Figure 2, Supplemental Figure 3**), demonstrating good reproducibility across biological replicates.

Subsequent differential abundance analysis was performed separately for each pairwise comparison using DESeq2 (12), accounting for biological replicate and experimental group. The main comparison group used to analyze toxicity and train classifiers on was the induced versus uninduced conditions at generation 14, with $\log_2$-fold change defined as induced relative to uninduced abundance; negative values therefore indicated induction-associated depletion. Size factors were estimated using the “poscounts” method. P-values were obtained using DESeq2 Wald tests and adjusted using the Benjamini–Hochberg procedure, while $\log_2$-fold changes were shrunk using the package “apeglm” (13) to improve the stability of effect-size estimates.

Designs showing induction-associated depletion were interpreted as imposing a growth burden upon expression. Before labeling designs as toxic, we excluded those with insufficient sequencing data, defined as an average DESeq2-normalized count (base mean) below 5, which also removed missing adjusted p-values. Remaining designs were classified as toxic if they had an “apeglm”-shrunken $\log_2$-fold change less than or equal to −1 and a Benjamini–Hochberg-adjusted p-value less than 0.05, leaving 6,759 BindCraft and 28,183 metagenomic sequences for downstream analysis (**Supplemental Figure 5**). Toxicity labels were then merged with the corresponding translated amino acid sequences for protein language model embedding and machine-learning analyses. Volcano plots were generated from the shrunken DESeq2 results to visualize the relationship between effect size and statistical significance for each comparison.

#### S7. Cell free GFP expression assay

To assess whether individual putative anti-CRISPR proteins (Acrs) adversely affected cell-free transcription and translation, putative Acr toxicity was evaluated using the GFP reporter system in the absence of nuclease and gRNA. Acr DNA templates were amplified by PCR, and amplicon sizes were verified by agarose gel electrophoresis. PCR products were used directly in cell-free expression reactions without further purification.

Acr proteins were expressed using PURExpress (NEB E6800) according to the manufacturer's instructions. For each Acr, an individual 1.5 µL PURExpress reaction was prepared containing 0.45 µL of the corresponding Acr PCR product. Reactions were incubated at 37°C for 2 h to allow Acr protein expression.

Following expression, GFP reporter reactions were assembled to a final volume of 10 µL. Each reaction contained 3 µL reaction buffer, 3 µL cell-free extract, and 1.5 µL of the corresponding Acr expression reaction. Reaction buffer and cell-free extract were prepared as described previously (14). GFP reporter DNA was added to a final concentration of 2 nM, and nuclease-free water was added as necessary to bring the total reaction volume to 10 µL.

A control GFP expression reaction containing the same components but lacking Acr expression product was included for comparison. Reactions were incubated at 37°C for 3 h. Endpoint GFP fluorescence was measured using a fluorescence plate reader to determine the ability of the cell-free transcription and translation system to produce the reporter in the presence of each Acr.

Acr proteins were classified as toxic if the GFP fluorescence was less than 50% of the fluorescence measured in the control reaction lacking Acr. This threshold was applied to identify Acrs that substantially interfered with the cell-free expression system independently of nuclease activity. Reactions were performed in triplicate, and replicate measurements were used to calculate the standard error.

#### S8. Monoculture growth assays

Transformed BL21(DE3) *E. coli* cells with Acr-containing plasmid were grown for 6 hours to overnight in 96-deepwell plates (500 µL, 900 rpm shaking) from single colonies at 37°C, in LB media containing 50 µg/mL kanamycin and 0.5 mM IPTG. Then, cells were diluted in the same medium to a total OD600 of 0.01, with or without additional doxycycline (100 ng/mL total in media) added for uninduced and induced conditions. Per seed culture, growth replicates (200 µL, specific replicate information in figure captions) were aliquoted into 96-well plates in induced vs uninduced conditions, and plates were incubated at 37°C, with shaking at 2.5 amplitude, 840 seconds shaking in a Tecan Spark plate reader, measured every 15 minutes for a total of 12 hours, with 8 mL total water in the humidity cassette to prevent evaporation and subsequent edge effects. Blank media were included to provide a background comparison.

For investigating whether NGS-depletion translated to monoculture toxicity, we selected sequences based on their depletion magnitude in the pooled NGS screen, sampling a ladder that spanned the observed range of $\log_2$-fold changes. Later monoculture validation assays used the same experimental conditions listed above, and sequence selection for monoculture validation is listed within each section.

#### S9. Protein sequence representations

We used the 300-million-parameter ESM-C protein language model (esmc_300m) to convert each protein sequence into a numerical representation for downstream classification (15). Protein sequences were embedded following the usage described in the EvolutionaryScale ESM GitHub repository (https://github.com/Biohub/esm), with adaptations from the ESM-C embedding extraction script by Vieira et al. (16).

Each sequence was tokenized using the ESM-C tokenizer without length truncation or padding, with beginning-of-sequence (BOS) and end-of-sequence (EOS) tokens removed to prevent length-confounding. The remaining residue-level vectors were averaged to generate a single 960-dimensional mean-pooled embedding for each protein. These embeddings were used as the input features for all downstream models, trained through the scikit-learn library (17). Mean-pooled embeddings instead of residue-level were used based on previous studies that showed generally higher performance by the mean-pooled embeddings (16).

#### S10. Homology aware dataset partitioning

The two labeled libraries (metagenomically-mined, $n$ = 28,183; BindCraft-designed, $n$ = 6,759) were concatenated with 50,000 length-matched UniRef50 sequences (70–140 aa) as a general natural control (18) and clustered jointly with MMseqs2 (19) easy-cluster (--min-seq-id 0.30 --cov-mode 0 -c 0.80 --cluster-mode 0). Clusters were the unit of assignment: all members of a cluster share a partition. Four in-house functional BindCraft anti-CRISPR hits were mapped to their clusters, and those clusters (8 sequences in 4 clusters) were removed from the pool before splitting and retained as a functional held-out set. Remaining clusters were split 80/20. Clusters containing at least one labeled sequence were stratified by a compound label of source class × toxicity (metagenomic/BindCraft × toxic/nontoxic); a cluster whose labeled members disagreed (4% of clusters) was stratified by its most frequent label, with ties broken arbitrarily; clusters containing only UniRef sequences were split without stratification. UniRef sequences co-clustering with a labeled sequence inherited that cluster's assignment. Train and test sets were then separated by library origin. Clustering and splitting were repeated five times with independent seeds; MMseqs2 clustering is unseeded, so replicates differ in clustering as well as partition.

#### S11. Classifier training and ensemble rules

##### ToxFilter training and threshold selection

Before full training, an ablation tested cross-library transfer: 20 PCA components of the 960-dimensional ESM-C embeddings were fed to a Radial Basis Function support vector machine (RBF SVM) with fixed hyperparameters, trained on one library and evaluated on both.

Each training set (BindCraft and metagenomic) was then used independently for cross-validated model selection with a cluster-aware, stratified, grouped 5-fold cross-validation (CV). The grid spanned PCA dimensionality (20–300 components, for dimensionality reduction to limit overfitting) and six classifier families of diverse architecture: a dummy classifier (random baseline for imbalanced prediction), logistic regression (LR), support vector machines (SVM; linear and RBF kernels), random forest (RF), XGBoost, and a multilayer perceptron (MLP), all using class-balanced weighting where available to address the toxic/nontoxic imbalance. Because a screening filter aiming to improve hit rate must maintain a low false-positive rate (predicting a sequence toxic only when confident, so that functional binders are not discarded) models were selected to maximize average precision (AP). Operating thresholds were frozen on out-of-fold (OOF) predictions independently of model selection: for the BindCraft classifier, the threshold achieving 75% OOF precision (a reliable precision without excessive recall loss given the PR tradeoff); for the metagenomic classifier, which had a hard precision ceiling near 40% at negligible recall due to greater imbalance (**Results**, **Supplemental Figure 11**), the threshold maximizing the Matthews correlation coefficient (MCC) instead. Hyperparameter grids used are available on the GitHub ToxSynFilter repository.

##### NatFilter training

NatFilter was trained on the concatenated cluster-aware training sets from all three sources (BindCraft, metagenomic, and downsampled UniRef50) labeled by library origin, reduced to 20 PCA components, using a simple RBF SVM. A single pass without extensive GridSearchCV already yielded near-perfect classification (AUROC = 0.999; **Results**), which we attribute to the drastic separation of designed and natural sequences in embedding space (**Results**). Because this left few BindCraft sequences on the natural side, a relaxed decision rule was applied at inference to flag the most natural-looking designs for enrichment: a sequence whose argmax was BindCraft was reassigned to the natural class when $P(\text{BindCraft}) \leq 0.8$, where $[P(\text{metagenomic}) + P(\text{UniRef50}) + P(\text{BindCraft})] = 1$ — and was labelled with whichever of the two natural classes had the higher probability. The classifier was evaluated on the concatenated, labeled held-out test set and repeated across five seeds for ensemble inference.

##### Ensemble inference and double filtering

ToxSynFilter contains: (i) ToxFilter, which is an ensemble of five classifiers trained on five independent data splits (seeds ‘5132026’–‘5132030’), each with its own MMseqs2 clustering, cross-validation folds and grid-selected estimator, and (ii) NatFilter, an ensemble of five classifiers which evaluates naturalness, which uses the same five-seeded train-test splits as well as seeds that ToxFilter models were trained on.

A sequence passed ToxSynFilter if it was predicted nontoxic by the ToxFilter and natural-like (metagenomic or UniRef50) by the NatFilter. For inference, sequences predicted toxic unanimously across all five seeds were compared against sequences unanimously predicted nontoxic and natural-like. Therefore, unanimity across all five seeds was the default criterion for passing or failing the double-filtering strategy, unless noted otherwise.

#### S12. Selection of untested generative designs

BindCraft (n = 3008), BoltzGen (n = 3995) and RFdiffusion3 (n = 2418) designs that had not been included in the pooled assay were scored as described above. For monoculture validation, we prioritized designs by mean predicted toxicity probability, selecting those with the highest probabilities among predicted-toxic designs and the lowest probabilities among predicted-nontoxic designs. Where two designs among the top-ranked sequences were alternative ProteinMPNN redesigns of the same BindCraft trajectory, only the higher-ranked was retained. Because only three RFdiffusion3 designs met the unanimous toxic agreement, the remaining two RFdiffusion3 selections were supported by four of five seeds.

#### S13. Transfer to the CAR T dataset

Transferability was tested on a publicly available CAR-T cell proliferation-based NGS dataset (2). Sequence recovery in the source dataset was defined as: recovered when represented by at least 25 NGS reads in all six samples collected after the two-week proliferation assay (triplicate CD20-positive target-cell cocultures and triplicate CD20-negative control cultures, adding up to six total); non-recovered otherwise. Thus, CAR-T non-recovery was not based on magnitude of depletion, but rather by a hard cutoff of raw read count for either experimental condition.

The CAR-T study repository provided sequences that were either ProteinMPNN/SolubleMPNN-designed or non-MPNN-designed. The two subsets were evaluated separately using ToxSynFilter. For this study, ToxFilter and NatFilter within ToxSynFilter were used separately to isolate prediction effects. K+E fractions for analysis were computed per sequence and compared between predicted-toxic and predicted-nontoxic sequences using two-sided Mann–Whitney–Wilcoxon tests.

Ten total sequences were selected for monoculture testing, and were primarily selected to evaluate whether ToxFilter-predicted toxic sequences from the CAR-T non-recovered library were indeed toxic to *E. coli*. Because non-recovery could reflect either proliferation-associated depletion or failure of the construct to be represented in the sequenced library at all, we required candidates to be detectably present in every sample. Of the 8,961 MPNN-derived designs, 22 were classified as toxic by all five model seeds, and 18 of these 22 were non-recovered. Of those 18 non-recovered designs unanimously classified as toxic by all five model seeds, 13 were excluded for incomplete library representation: 11 had zero reads in all six postproliferation samples, and 2 were detected in only four of the six. The remaining five had at least one read in every sample. Three of these belonged to the same design family (55–74% pairwise identity; same submitting team), so one representative was retained. Further, the toxic arm was completed with two designs classified as toxic by four of five seeds. The five nontoxic controls were classified as nontoxic by all five seeds.

Since almost all the true-positive sequences were classified as BindCraft-like and vice versa for the true-negative arm, we conducted an additional analysis to verify whether NatFilter can enrich for sequence recovery in the CAR-T study post-hoc. Since sequences were similar within each individual team, the 8,961-MPNN sequence dataset was, in reality, much less diverse and dependent only on 22 design teams. Therefore, we conducted a bootstrap of 5,000 resamples over the 22 design teams, resampling whole teams with all their sequences and recomputing the sequence recovery rate between ToxFilter-nonpassers (toxic) only, ToxFilter passers but synthetic-like, and ToxFilter and NatFilter passers. Confidence intervals are the 2.5th and 97.5th percentiles of the resample distribution.

#### S14. Model interpretation and visualization

##### Model interpretation

To interpret the models, SHAP values were computed over the PCA components of the ESM-C embeddings to rank the components most influential for each classifier (SHAP target: P(toxic) for ToxFilter; the SVC decision function for the BindCraft class of the NatFilter). The top-ranked components were then correlated (Spearman) with computable sequence-level physicochemical properties to identify interpretable drivers (**Results**, **Supplemental Figure 28**).

##### Additional analysis of K+E fraction-related metrics and naturalness

K+E fraction - dependence of ToxSynFilter models was evaluated by K+E matched stratified binning and inference on held out test set data over five split seeds, using the ensemble filters. ToxFilter was evaluated by splitting data to quintiles while NatFilter was done by splitting data to deciles. Additional details are available in the Jupyter notebooks and python scripts in the GitHub repository.

Analysis of sequence composition between natural and nonnatural-predicted untested *de-novo* sequences is also available in the GitHub repository.

##### Dimensionality reduction and visualization

For visualization, mean-pooled ESM-C sequence-level embeddings were either used as is (960 dimensions) or reduced to 20 PCA components, depending on the plot displayed. Latent-space maps used either PCA directly (**Figure 2b,c**) or UMAP (15 neighbors, minimum distance 0.1, 2 components unless otherwise noted). Neighbor sweeps ($n = 4–20$) and minimum-distance sweeps (0.01, 0.1, 0.5) confirmed the qualitative synthetic-versus-natural structure was robust (**Supplemental Figure 15**).

#### S15. Toxic sequence resurfacing

Parents were BindCraft binders that were experimentally toxic in the pooled NGS depletion assay, and predicted toxic and BindCraft-like by ToxSynFilter; they served as a post-hoc criterion asking whether toxic, synthetic-looking sequences that our models correctly flag can be rescued. We highlight two parents, where one was severely depleted from the NGS-assay ($\log_2$-fold change = −5.34), and one moderately depleted ($\log_2$-fold change = -1.87). The high-depletion parent was classified toxic by 4/5 ToxFilter ensemble models whereas the moderate-depletion parent was classified toxic by 5/5 model seeds. We tested other candidates, but the others failed rescuing due to inability to fold back properly or pass the pre-existing BindCraft filters downstream.

Target-facing interface residues were kept locked per BindCraft’s workflow. Interface residue information was taken from BindCraft output. A total of 29/81 residues and 27/77 were interface residues for the severe and moderate depletors, respectively. These positions were held fixed and the remaining binder positions were redesigned with SolubleMPNN, generating 1,000 variants per parent at each of six sampling temperatures (0.3, 0.5, 0.7, 1.0, 10, 100). As a sequence-space control, an additional 1,000 variants per parent were generated at $T = 100$ with no residues fixed (full chain-B redesign); this control was embedded and analyzed in sequence space only and was not passed through the classifiers or AlphaFold2. Cysteine was excluded from the candidate amino acid list for redesign.

Variants were scored independently by the full ToxSynFilter (Tox + NatFilter over 5 seeds). A variant passed double filtering if all five seeds predicted it to be nontoxic and natural-like under the relaxed rule described in **S11**. All survivors were re-predicted with AlphaFold2 analogous to BindCraft's validation path. Acceptance used same conditions as BindCraft's default_filters.json, including pLDDT ≥ 0.80, pTM ≥ 0.55, i_pTM ≥ 0.50 and i_pAE ≤ 0.35. Across the two parents, 12,000 variants entered the funnel (1,000 per parent per temperature): 10,319 were called nontoxic by all five seeds, 7,256 both nontoxic and natural by all five, and 1,735 additionally cleared the AlphaFold2 confidence gate. SolubleMPNN and AlphaFold2 commands, checkpoints, settings files and seeds are in the GitHub repository.

For monoculture validation, ten resurfaced candidates (five per parent) out of 161 that cleared all filters (as well as additional BindCraft's full PyRosetta interface filter set), were selected. Candidates were selected at each MPNN sampling temperature rather than from a single temperature, so that the tested set spanned the range of sequence diversity. Within each temperature, we selected variants with low mean predicted toxicity across the five model seeds, and required that no two selected variants shared more than 74% sequence identity.

#### Supplemental Tables and Figures

**Supplemental Table 1. Library background on designed BindCraft sequences.**

| Target Nuclease | Sequences ordered | Sequences in Train + Test |
| --- | --- | --- |
| SpCas9 | 544 | 537 |
| LbCas12a | 1629 | 1441 |
| AsCas12f | 655 | 604 |
| opCas9-1 | 743 | 724 |
| BhCas12b | 1262 | 1203 |
| SaCas9 | 1244 | 1088 |
| Nme1Cas9 | 655 | 614 |
| EvoCas12f-1 | 602 | 548 |

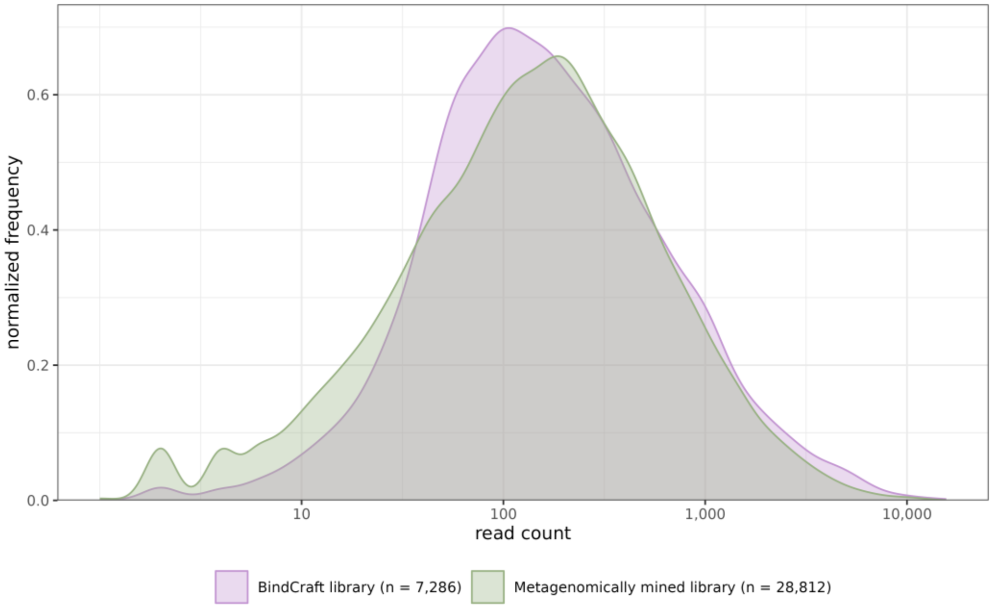



**Supplemental Figure 1. BindCraft library and metagenomic library NGS read count coverage.** Metagenomically-mined sequences (n=28,812) and BindCraft-designed sequences (n = 7,286) share similar read count coverage ratios and spread. To account for differences in library size, the normalized frequency density is plotted over read count number.

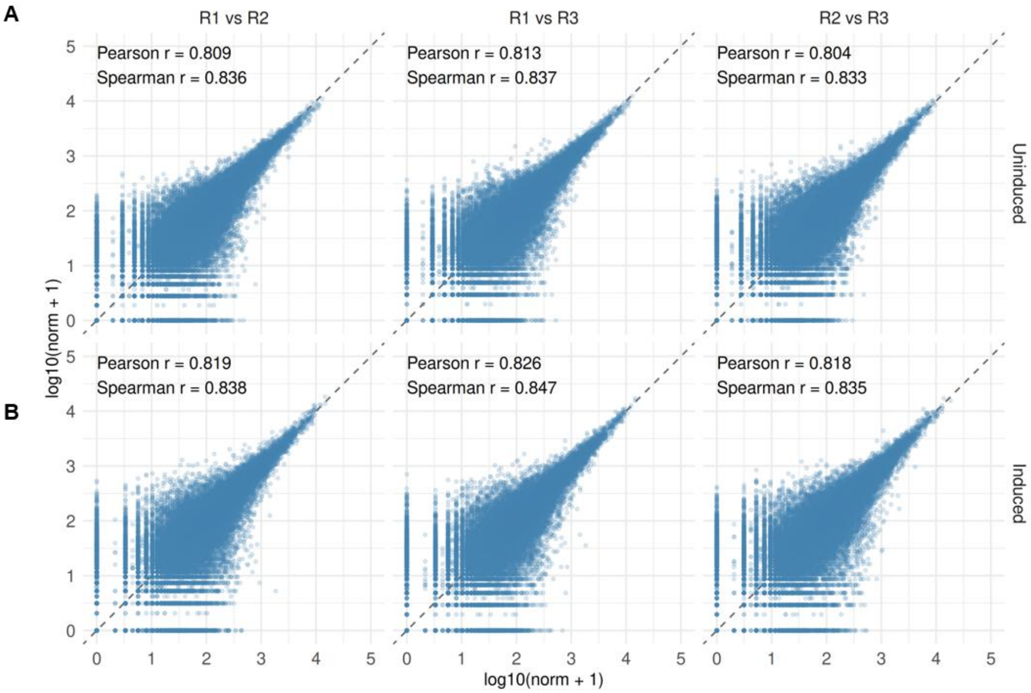



**Supplemental Figure 2. Biological replicate read count consistency for metagenomically-mined library.** Reads were generally correlated between the three biological replicates at 14 generations for (A) uninduced and (B) induced samples, with Spearman and Pearson correlation coefficients above 0.8. “R1,” “R2,” “R3” are replicates 1, 2, and 3, respectively.

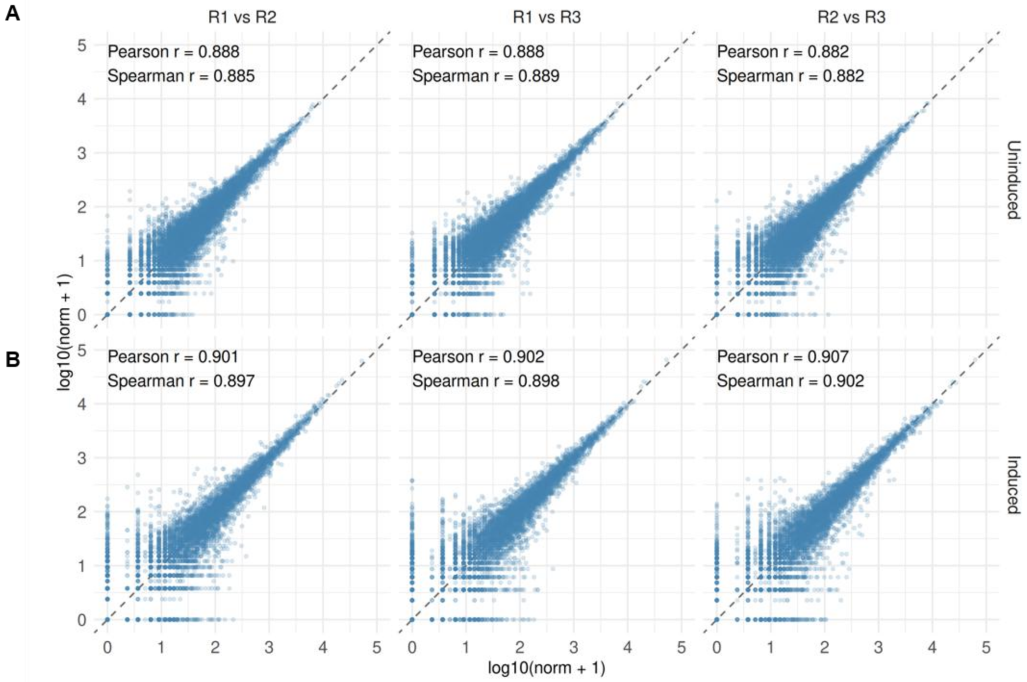


**Supplemental Figure 3. Biological replicate read count consistency for BindCraft library.** Reads were generally correlated between the three biological replicates at 14 generations for (A) uninduced and (B) induced samples, with Spearman and Pearson correlation coefficients above 0.88. “R1,” “R2,” “R3” are replicates 1, 2, and 3, respectively.

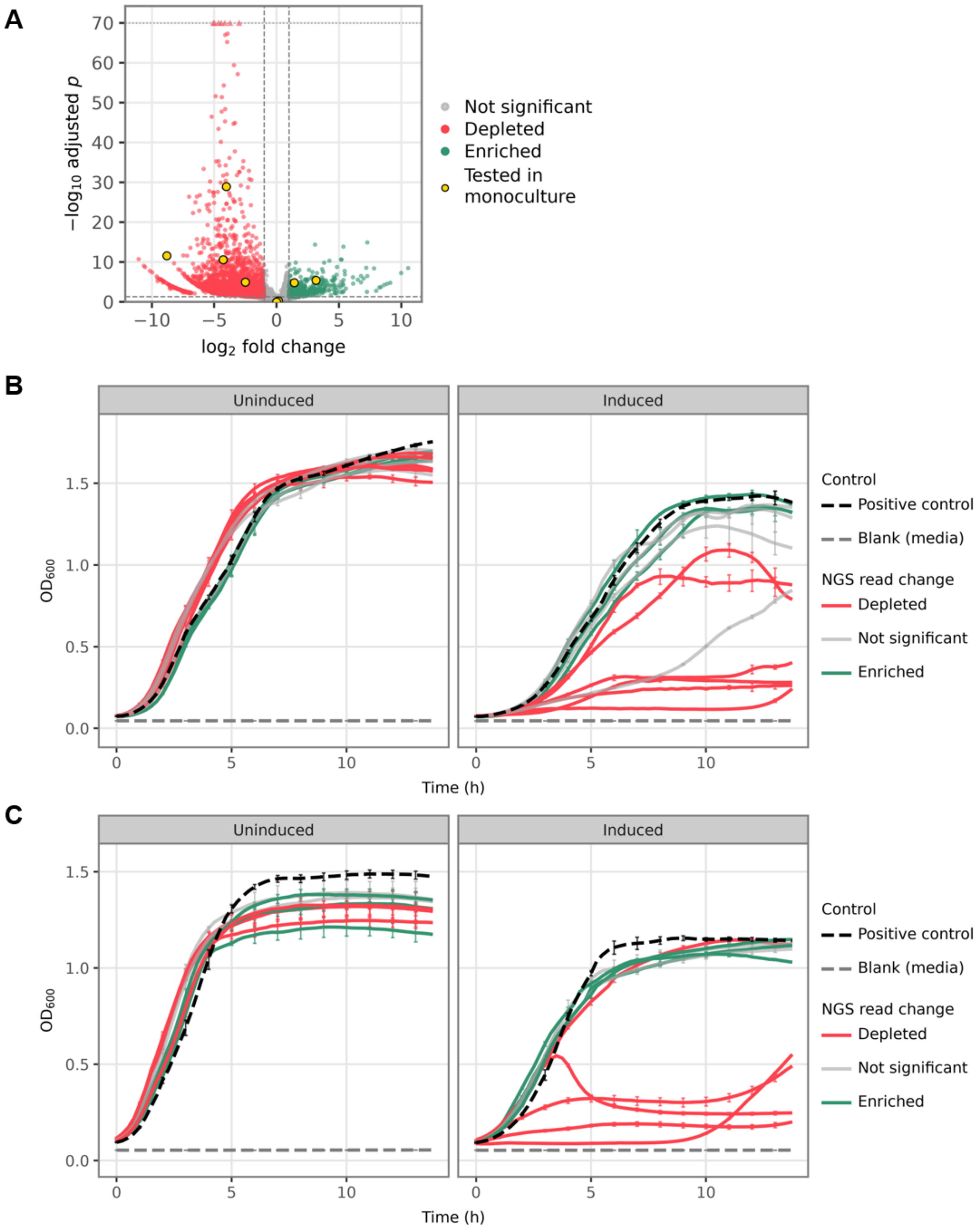


**Supplemental Figure 4. NGS-depletion is a high-throughput proxy of actual growth inhibition.** (A) Metagenomically-mined library yields significantly depleted and enriched sequences. Red = depleted, Green = enriched, Gray = no significant difference. Yellow points are sequences selected for monoculture growth rate testing. Y-axis is cut off at a value of 70 for visualization, and plots higher points at the maximum line. Uninduced versus induced conditions for monoculture assays are shown for (B) BindCraft-generated sequences and (C) metagenomically-mined sequences. Enriched sequences for both libraries do not show noticeable monoculture growth reduction whereas all depleted sequences in BindCraft and all but one in the metagenomic library showed growth inhibition. Non-significant groups generally do not demonstrate significant growth inhibition except for one BindCraft-designed sequence. Error bars represent standard deviation of three growth replicates of each sequence.

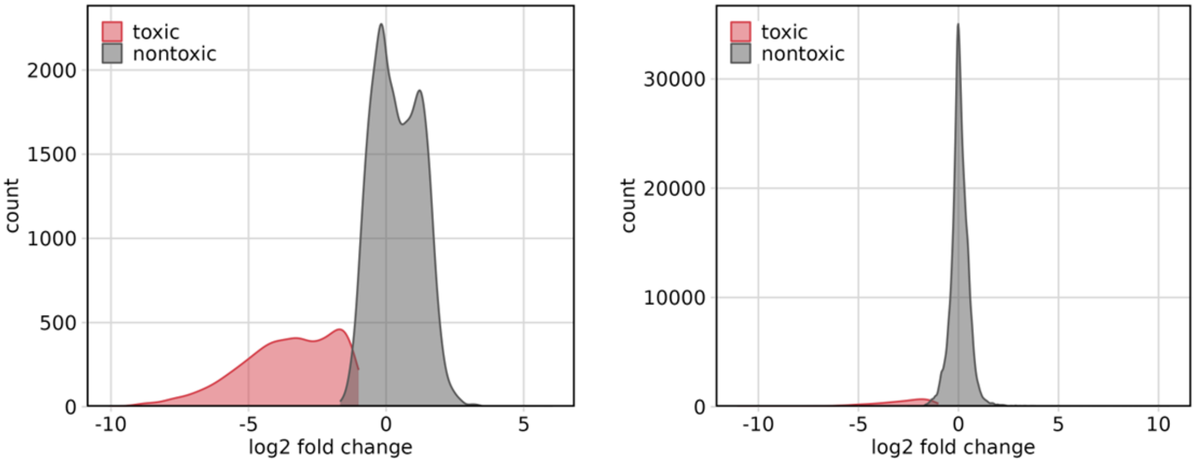


**Supplemental Figure 5. DESeq2-based BindCraft and metagenomic library toxicity data distribution after 14 bacterial growth generations.** Toxic vs. nontoxic distributions (red vs. gray) from DESeq2 analysis displayed. Sequences were considered toxic if their $log_2$-fold change was < -1 with adjusted p-value < 0.05. (left) BindCraft library distribution (n = 6,759). (right) Metagenomically-mined library distribution (n = 28,183).

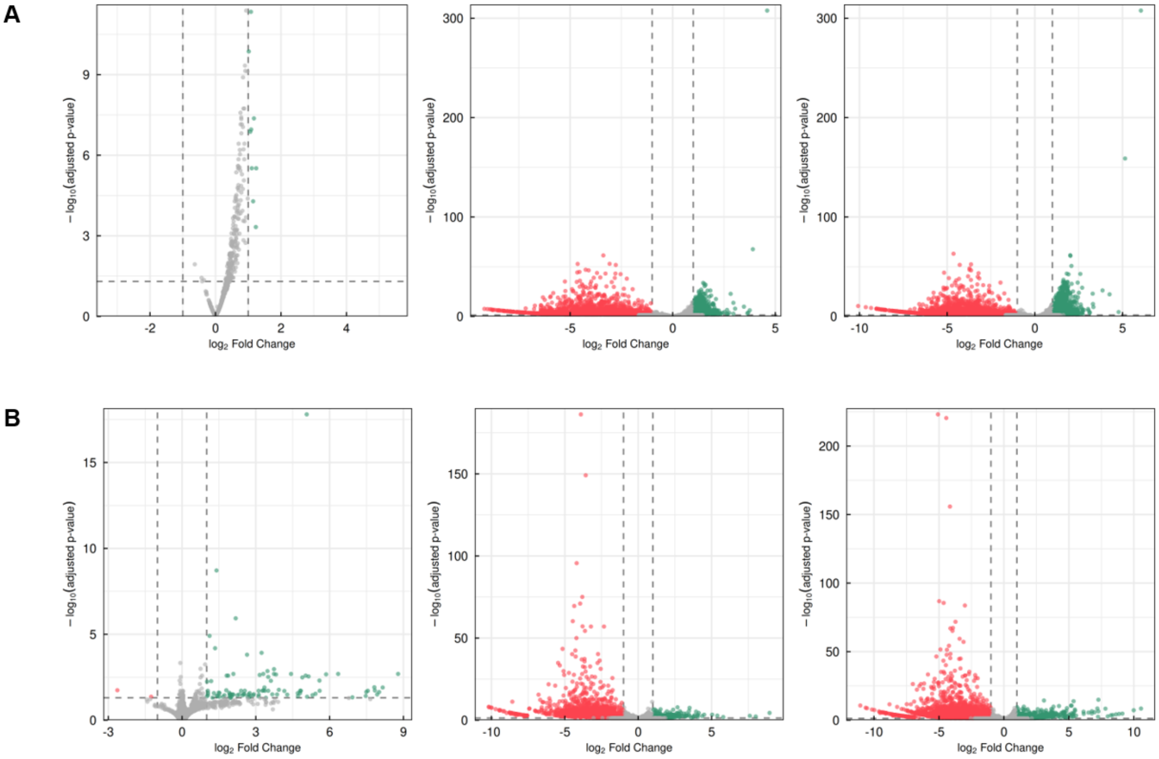


**Supplemental Figure 6. Multi-generation volcano plots show induction-based NGS depletion.** (left) Comparison of enriched vs depleted sequences between uninduced groups at generation 0 and generation 14 for BindCraft (A) and Metagenomic (B) library sequences. Comparison shows close to no depletion of sequences when inducer is not added, even after 14 generations for both libraries. (middle) Differential count analysis between induced vs. uninduced samples over 10 generations for the BindCraft (A) and metagenomic (B) library. (right) Comparison of induced groups after 14 generations of growth for BindCraft (A) and metagenomic (B) libraries. Each condition was conducted in three biological replicates. Enriched sequences are in green (Up) and depleted sequences are in red (Down). Sequences that had adjusted p-values $\geq 0.05$ or $\log_2$-fold change $\leq |1|$ were considered nonsignificant (NS, gray).

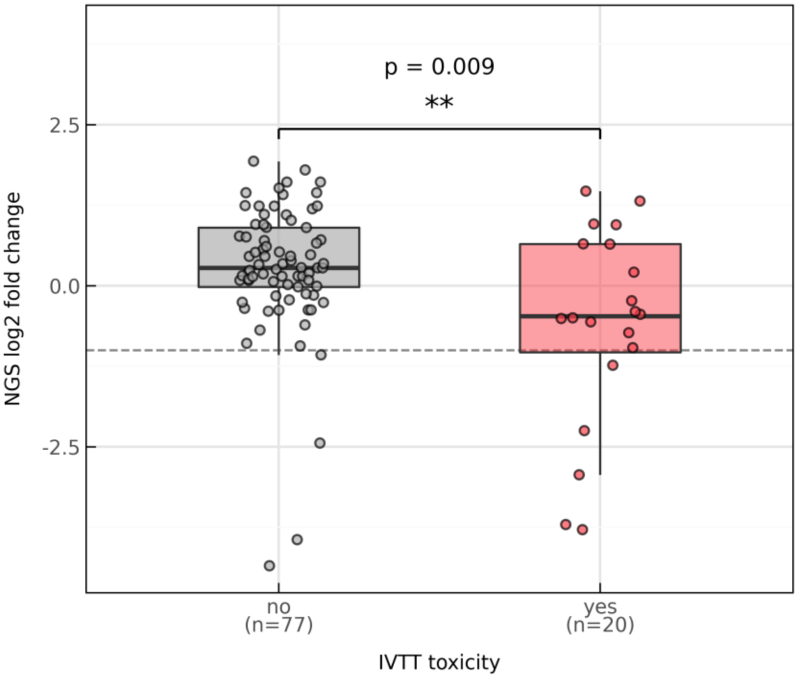


**Supplemental Figure 7. IVTT toxic sequences demonstrate higher read count depletion in bacterial pooled NGS fitness assay.** IVTT toxicity was measured by reduction in GFP reporter signal when sequences were expressed *in vitro* via IVTT, compared to control. Sequences with more than 50% reduction in signal were labeled as “IVTT-toxic.” Statistical testing was conducted by a two-sided Mann-Whitney U test. Asterisks denote a p-value under 0.05.

**Supplemental Table 2. True Anti-CRISPR functional sequences and similar clustered neighbors’ toxicity statistics.**

| ID | Role | baseMean | $\log_2$-fold change | padj | Toxicity |
| --- | --- | --- | --- | --- | --- |
| **T03A0593** | Functional hit | 841.7 | 0.52 | 0.0085 | No |
| **T03A0594** | Neighbor | 544.5 | 0.24 | 0.3 | No |
| **T08A0152** | Functional hit | 49.4 | 0.32 | 0.573 | No |
| **T08A0153** | Neighbor | 32.6 | -4.26 | 0.000022 | **Yes** |
| **T08A0263** | Functional hit | 32.1 | 0.71 | 0.245 | No |
| **T08A0264** | Neighbor | 19.9 | 0.03 | 0.97 | No |
| **T08A0445** | Functional hit | 26.3 | -0.4 | 0.451 | No |
| **T08A0444** | Neighbor | 8.2 | -4.73 | 0.011 | **Yes** |

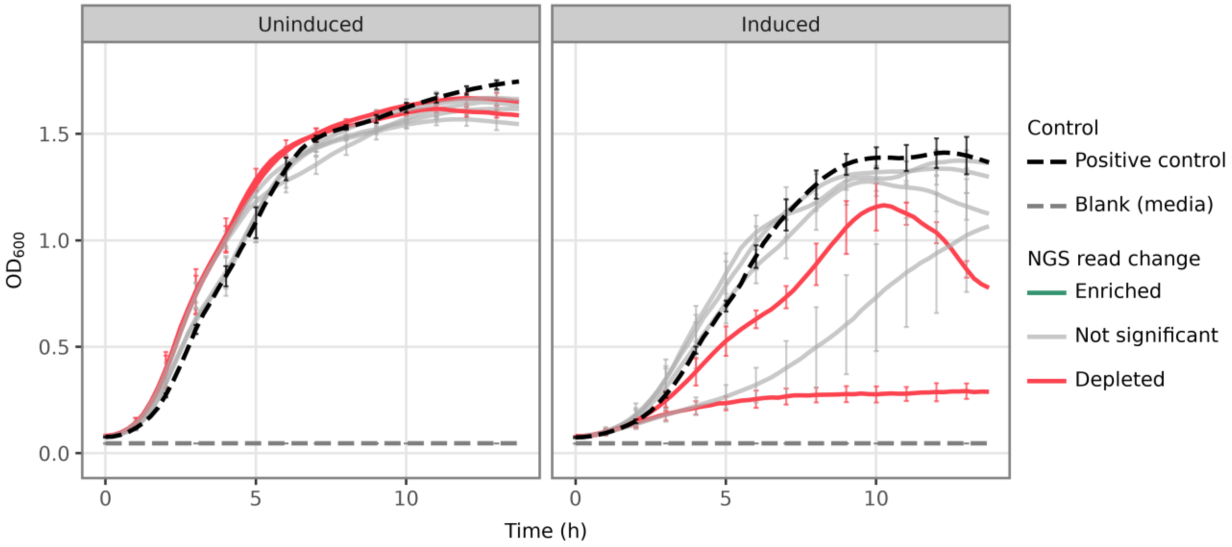


**Supplemental Figure 8. In-house validated functional sequences are mostly nontoxic, whereas NGS-depleted MPNN siblings cause significant growth reduction.** Functional sequences were neither enriched nor depleted significantly in the NGS screen (gray). Two of the MPNN-siblings of the functional hits were NGS depleted (red). Error bars are standard deviations of three growth replicates over two trials each.

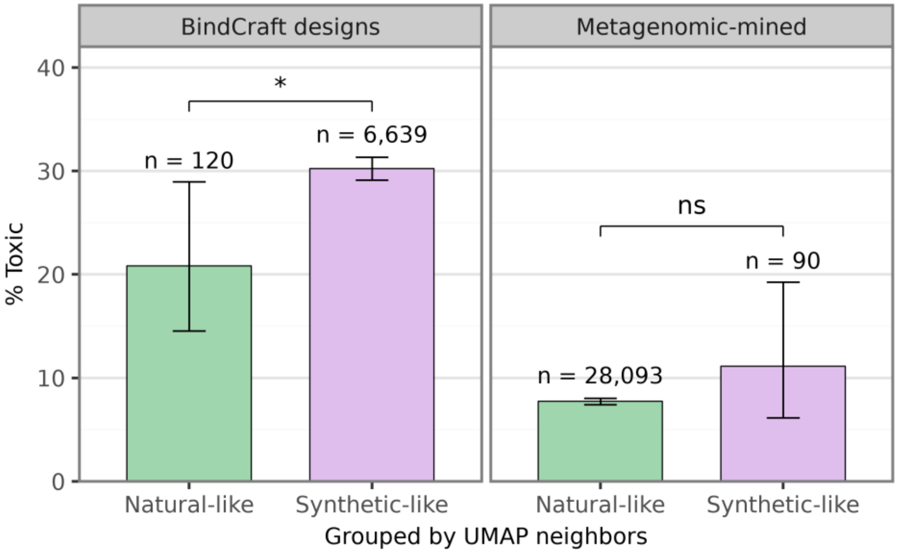


**Supplemental Figure 9. Sequences that look natural in embedding space impose less host-fitness burden.** BindCraft-based sequences that overlap with natural sequences (metagenomic or UniRef50) show significantly lower toxicity compared to ones that do not. The metagenomically-mined library was also consistent in direction, but the effect was not significant. Natural-like and synthetic-like groupings were made by projecting ESM-C embeddings of each library onto two dimensions by UMAP (n_neighbors = 15, min_dist = 0.1) and observing closest neighbors. If more than 7 neighbors were from natural libraries (metagenomic or UniRef50), sequences were considered natural-like, and synthetic-like otherwise. Fill denotes UMAP neighborhood rather than source library (green, natural-like; purple, synthetic-like). Whiskers are Wilson 95% binomial confidence intervals. Statistical analysis was done by two-sided Fisher's exact tests between the two groups within each library (* $p < 0.05$; ns, not significant).

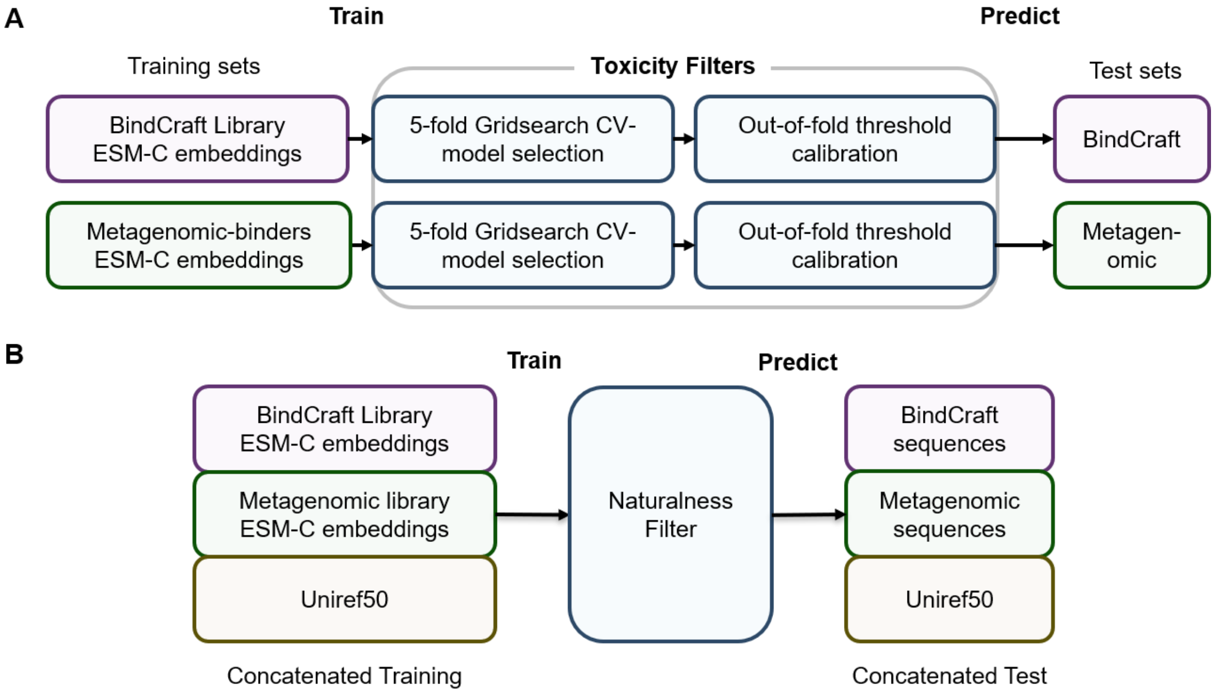



**Supplemental Figure 10**. **Training schematic of toxicity and naturalness classifiers.** (A) Training schematic for both metagenomic-based and BindCraft-based toxicity classifiers. Training embeddings along with labeled toxicity were split into 5-folds and were cross-validated for model and hyperparameter selection, and then the thresholds for classification were scanned on out-of-fold predictions (OOF) based on desired properties (threshold at which model achieves X% precision on OOF-set for BindCraft, and threshold at which model achieves highest Matthews correlation coefficient score for metagenomic-based library). Based on these steps, a final model with its corresponding threshold was locked and used to predict the held-out test sets. (B) Training schematic for naturalness classifier, NatFilter. NatFilter was trained on the concatenated homology-aware dataset containing BindCraft, metagenomically-mined, and downsampled UniRef50 training embeddings that serve as a control natural set. The test groups were also concatenated and were used to evaluate model performance on predicting the library origin of sequences. This was repeated for five different random seeds to obtain an ensemble inference model for downstream applications.

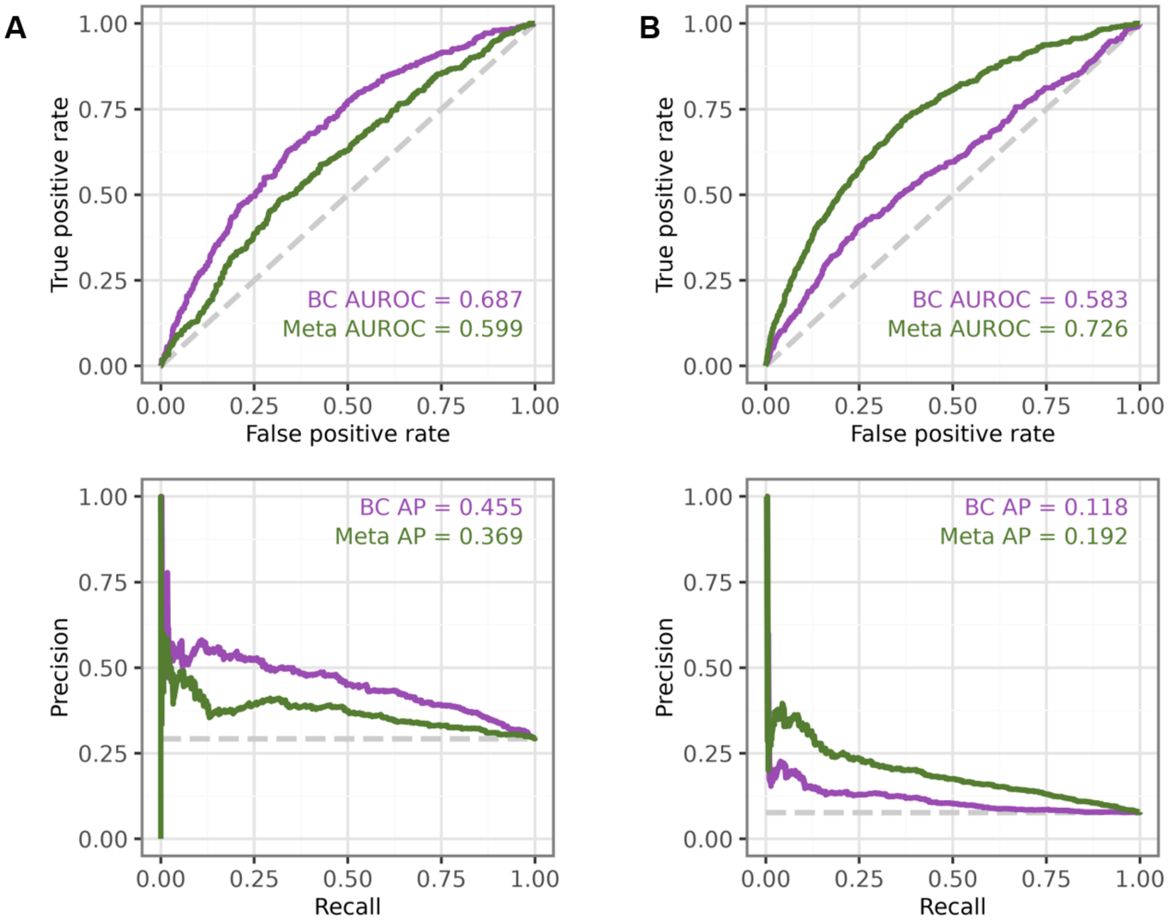


**Supplemental Figure 11. Toxicity prediction models trained on *de-novo* designed sequences do not transfer to natural sequences and *vice versa*, implicating source-specific toxicity drivers.** A model ablation study was conducted using a support vector machine (SVM) with same hyperparameters and PCA components (20) to train on either BindCraft or Metagenomic library data. AUROC (Area Under the Receiver Operating Characteristic curve) and PR (Precision-Recall) curves of both BindCraft- (purple) and metagenomic-(green) trained toxicity models against a held-out test set from the (A) BindCraft and (B) metagenomic libraries. Performance of each model collapses to near-random classifier levels once challenged to predict the other library binders’ toxicity. Due to dataset imbalance, the maximum achievable precision for most recall values was limited for the metagenomic-trained toxicity classifiers, necessitating different approaches in selecting models in later GridSearchCV steps.

**Supplemental Table 3. Model metrics of toxicity classifiers over five random seeds.** Random seeds affected train/test split, CV fold assignment in GridSearchCV, and model estimator weight initialization.

| Model | Metric | Mean | SD | Winning Model family |
|---|---|---|---|---|
| **BindCraft**<br>(Thresholded for 75% OOF precision) | Test Average Precision | 0.55 | 0.02 | MLP (2/5),<br>SVM (2/5), Logistic Regression (1/5) |
| | Test AUROC | 0.74 | 0.01 | |
| | Test Precision | 0.77 | 0.06 | |
| | Test Recall | 0.08 | 0.01 | |
| | Test MCC | 0.18 | 0.02 | |
| **Metagenomically-mined**<br>(Thresholded for highest MCC) | Test Average Precision | 0.21 | 0.01 | Logistic Regression (4/5), SVM (1/5) |
| | Test AUROC | 0.75 | 0.01 | |
| | Test Precision | 0.20 | 0.01 | |
| | Test Recall | 0.48 | 0.02 | |
| | Test MCC | 0.22 | 0.01 | |

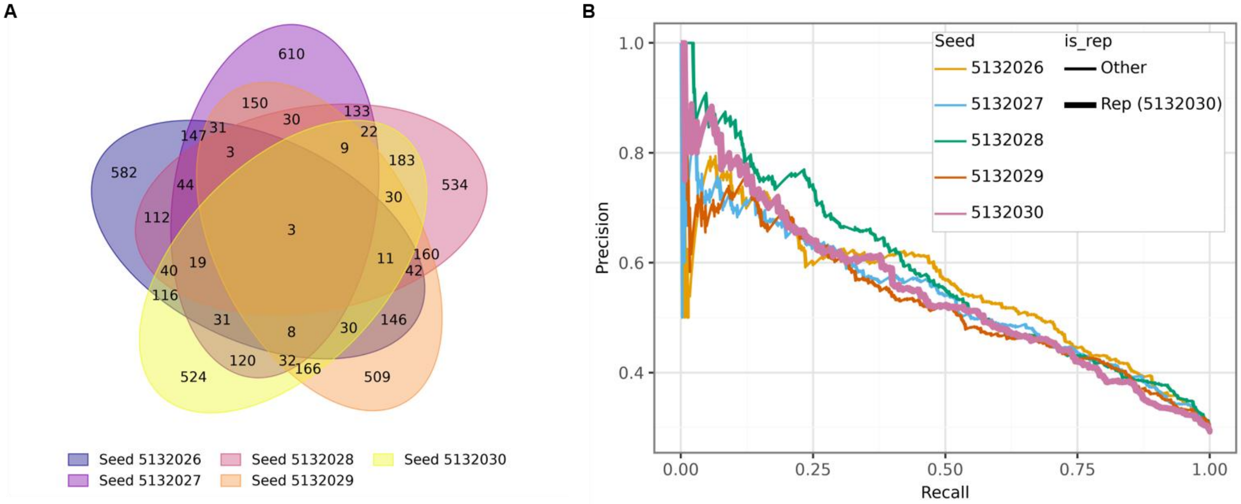


**Supplemental Figure 12. BindCraft test set overlap and precision-recall curves.** (A) 5-way Venn-diagram demonstrates minimal overlap between test dataset across seeds. (B) Precision-recall curves of different seeded-ToxFilter models on their matched test set data. PR curves demonstrate consistency across models despite the highly diverse test sets. Seed ‘5132030’ was selected as the representative model for the paper because it was the model with median PR-performance among all the seeds.

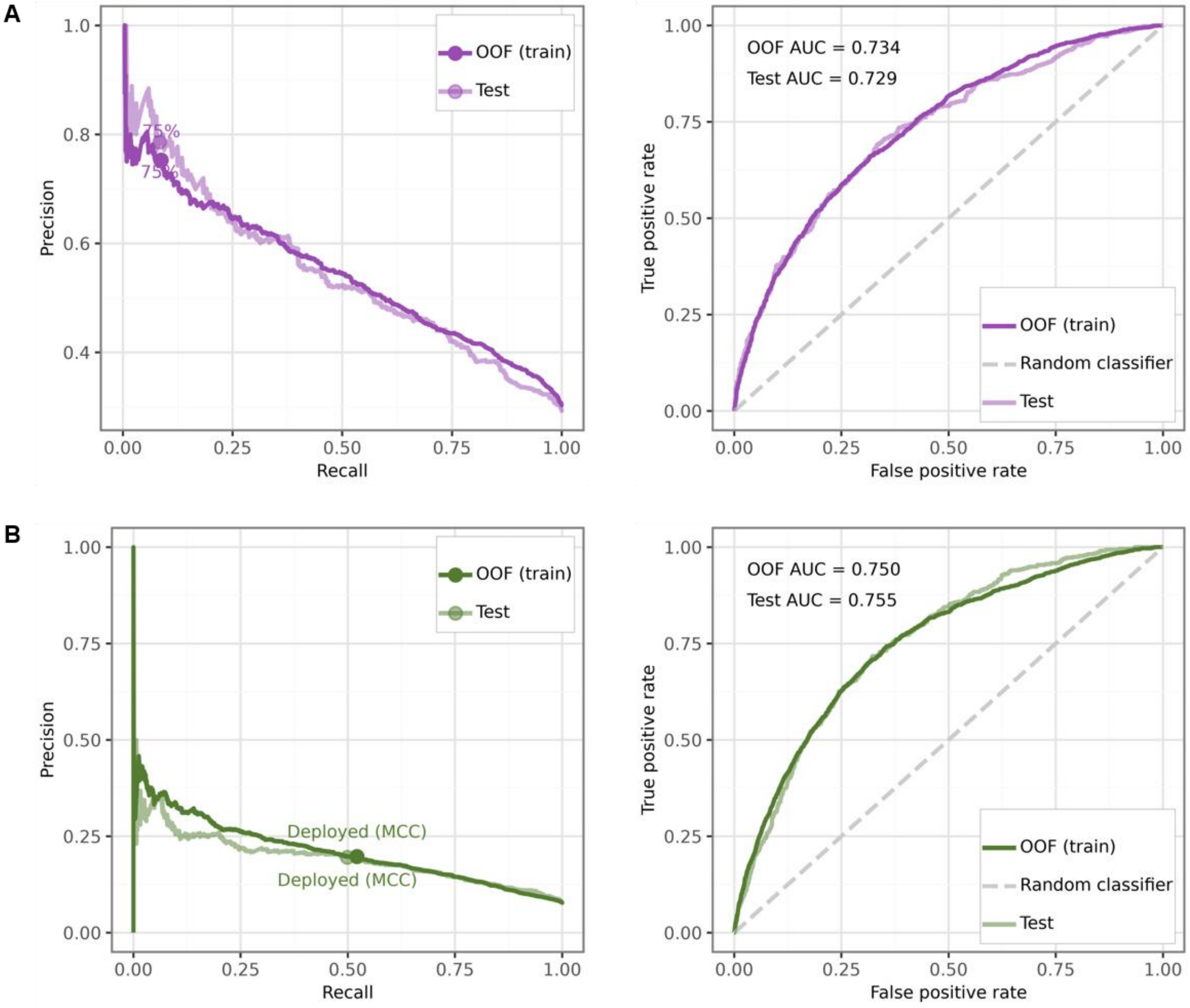



**Supplemental Figure 13. Precision-recall and AUROC curves of representative BindCraft and metagenomic toxicity classifier on held-out test data and out-of-fold train data.** Model performance of single seed (seed ‘5132030’) illustrated. (A) PR (left) and ROC (right) of the BindCraft-library model’s prediction on matched training and test datasets. Dots represent precision threshold frozen for downstream inference. Test-set AP = 0.55 (B) PR and ROC curves of metagenomically-mined putative binder library. Test-set AP = 0.19.

**Supplemental Table 4. MMseqs2 sequence clustering and seed diversity.** Across five seeds, the 28,183 metagenomic sequences formed 22,187 ± 7 clusters (~21% sequence collapse) and the 6,759 BindCraft sequences formed 4,035 ± 1 clusters (~40% collapse; the higher BindCraft collapse reflects MPNN siblings sharing a parent trajectory structure seed)

| seed | metagenomic | BindCraft | UniRef50-downsampled |
| --- | --- | --- | --- |
| **5132026** | 22188 | 4035 | 49731 |
| **5132027** | 22196 | 4034 | 49728 |
| **5132028** | 22186 | 4037 | 49728 |
| **5132029** | 22176 | 4035 | 49728 |
| **5132030** | 22189 | 4035 | 49730 |

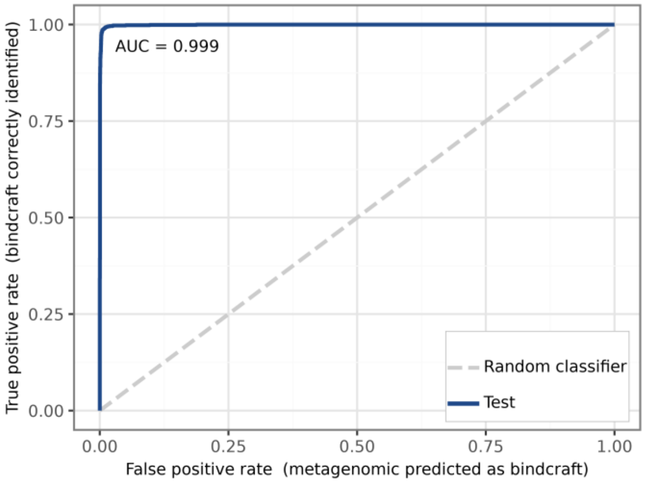


**Supplemental Figure 14. Unrelaxed NatFilter demonstrates a near-perfect performance distinguishing between metagenomic-like versus BindCraft-like sequences.** Classifier was trained on 20PCs transformed from 960 ESM-C embedding dimensions, using an RBF-SVM classifier. AUROC was 0.999 on predicting a held-out test set. Representative performance for seed ‘5132030’ shown.

**Supplemental Table 5. Sequences tested for double-filtering and transferability approach study.** This table summarizes different models used, target nucleases the sequences were designed against, and the total number of sequences that the inference was conducted against.

| Model | Target nucleases | Target trimming | Sequence Count |
| --- | --- | --- | --- |
| BindCraft | SpCas9,LbCas12a, BhCas12b | Yes | 3,008 |
| RFdiffusion3 | SpCas9, LbCas12a | Yes, identical to BindCraft | 2,418 |
| BoltzGen | SpCas9,LbCas12a, BhCas12b | No | 3,995 |

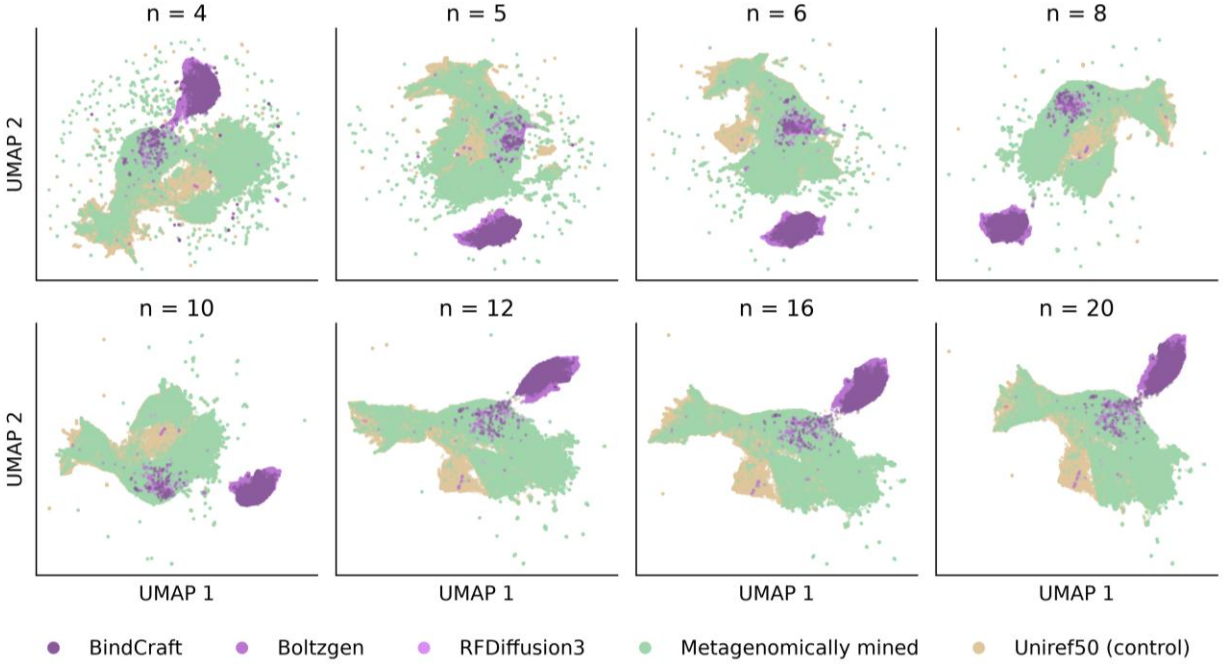


**Supplemental Figure 15. Representative UMAP neighbor sweep demonstrates consistent separation of synthetic-like versus natural sequence clusters.** Neighbors were scanned from n = 4 to n = 20 across two UMAP components. Regardless of neighbors, a clear clustering among *de-novo* designed binders was observed (BindCraft, BoltzGen, and RFdiffusion3) whereas the natural ones (metagenomically-mined and UniRef50 control sequences) were clustered separately. Altering minimum distance (0.01, 0.1, 0.5) did not change this behavior.

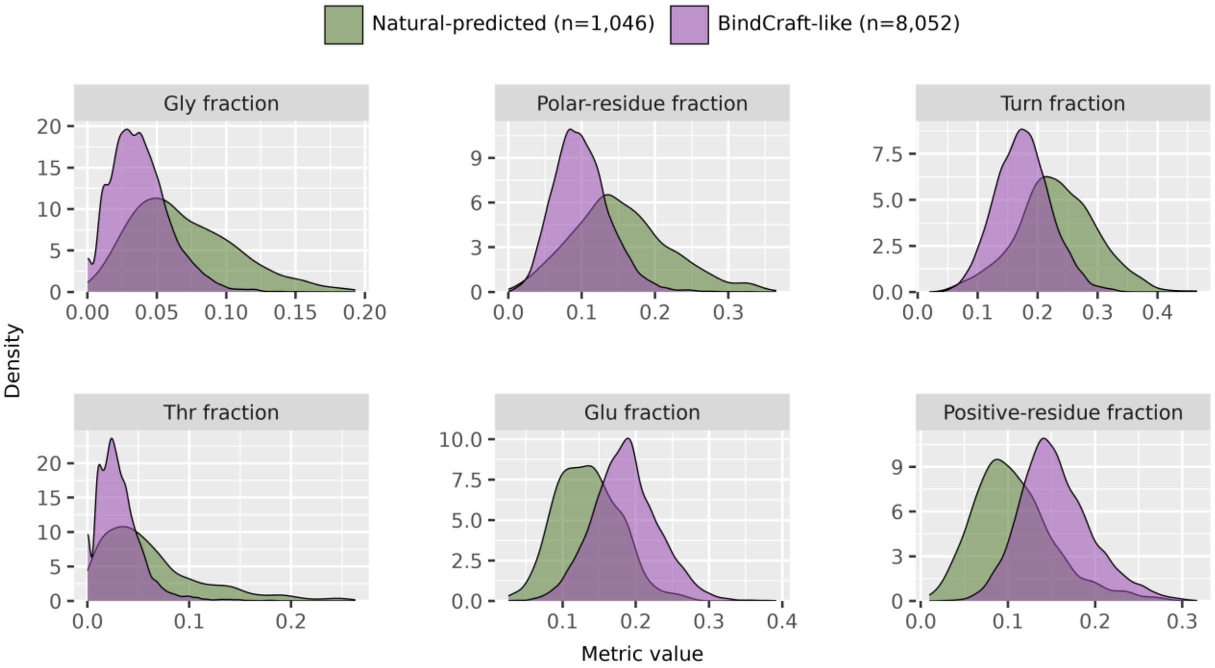


**Supplemental Figure 16. Natural-predicted designs possess fewer helix-related residues than do synthetic-like designs.** 9,421 untested designs (BindCraft 3,008, BoltzGen 3,995, RFdiffusion3 2,418) were evaluated by NatFilter under threshold relaxation, and sequences predicted unanimously unnatural-versus-natural were compared based on sequence metrics. 323 designs were excluded for non-unanimous calls. Panels show the six metrics with the largest standardized mean difference among the 47 metrics computed, ordered by |Cohen's d|: Gly fraction (d = +1.34, mean 0.038 -> 0.070), polar-residue fraction (+1.27, 0.100 -> 0.154), turn fraction (+1.15, 0.176 -> 0.232), Thr fraction (+1.14, 0.031 -> 0.062), Glu fraction (-1.14, 0.186 -> 0.135) and positive-residue fraction (-1.14, 0.155 -> 0.107). Density curves are normalized within each group.

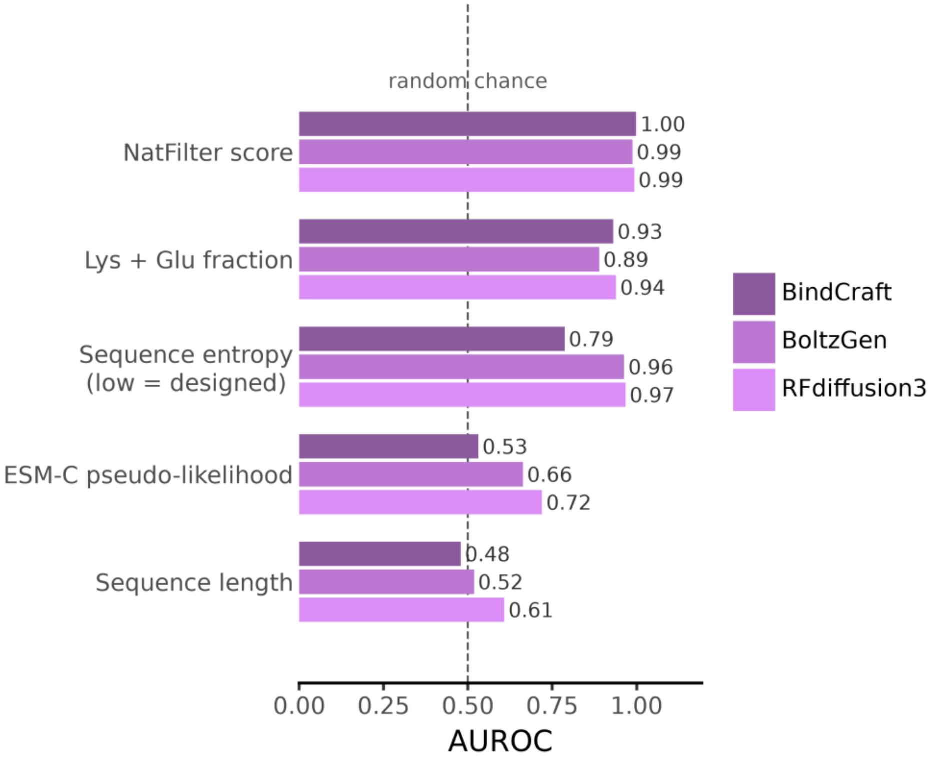


**Supplemental Figure 17. NatFilter outperforms ESM-C pseudo-log-likelihood in detecting *de-novo* designs.** Designs from BindCraft (n = 3,008), BoltzGen (n = 3,995) and RFdiffusion3 (n = 2,418) were each scored against the same 15,594 held-out natural sequences (5,610 metagenomic and 9,984 UniRef50; test split of seed ‘5132030’). Bars give the area under the ROC with 'designed' as the positive class; 0.5 (dashed line) is chance and a value below it signifies that the score points the other way.

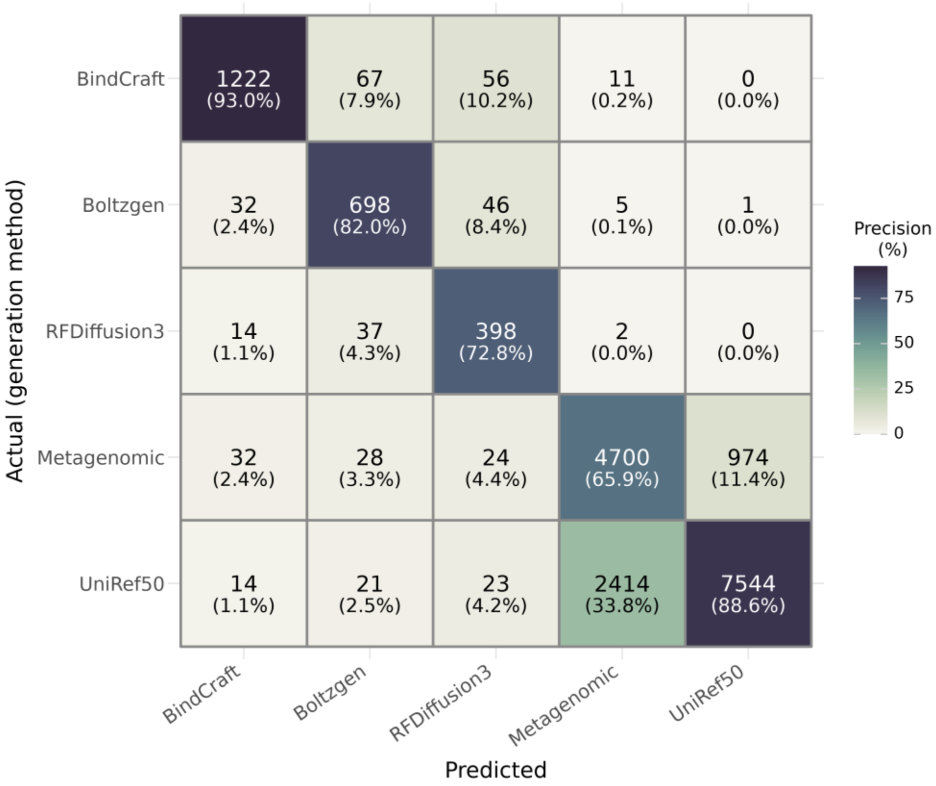



**Supplemental Figure 18. Confusion matrix of multi-classifier adaptation of NatFilter.** The model was trained on MMseqs2 30% identity clustered training set (8:2 stratified split) and tested on a held-out test dataset. The classifier is able to distinguish between *de-novo* design tools with relatively high precision.

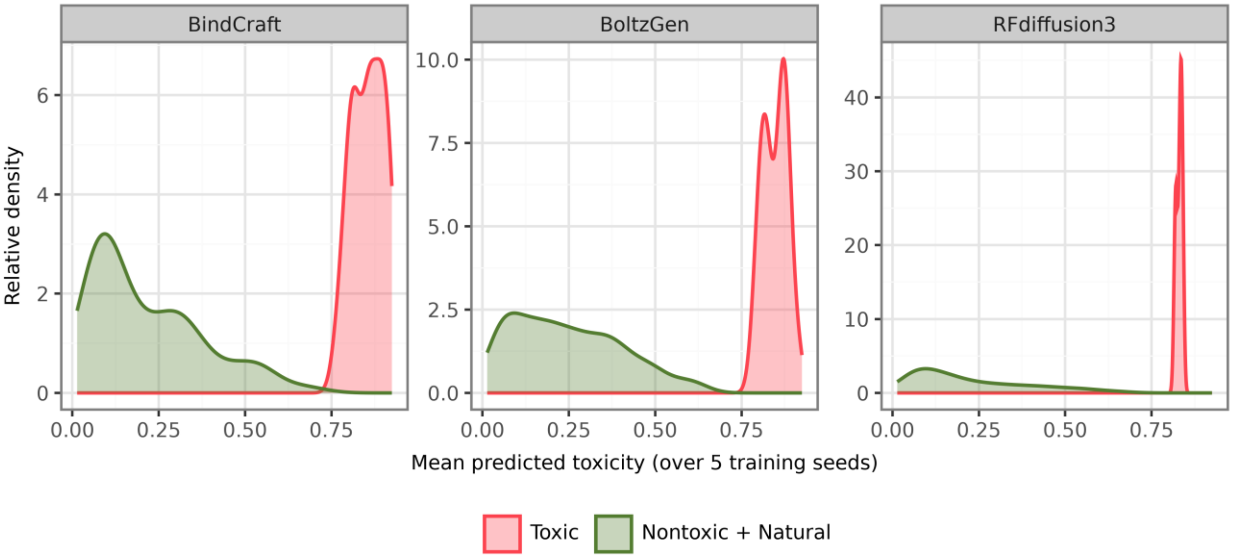



**Supplemental Figure 19. Probability distributions of BindCraft and RFdiffusion3 designs predicted by ToxSynFilter.** ToxSynFilter identified potentially toxic and nontoxic-natural sequences for all designed libraries tested. Distribution of toxicity probabilities for BindCraft, BoltzGen, and RFdiffusion3 designs are shown. Groups were determined based on unanimous voting across five model training seeds. Top five sequences in each group were selected for monoculture testing.

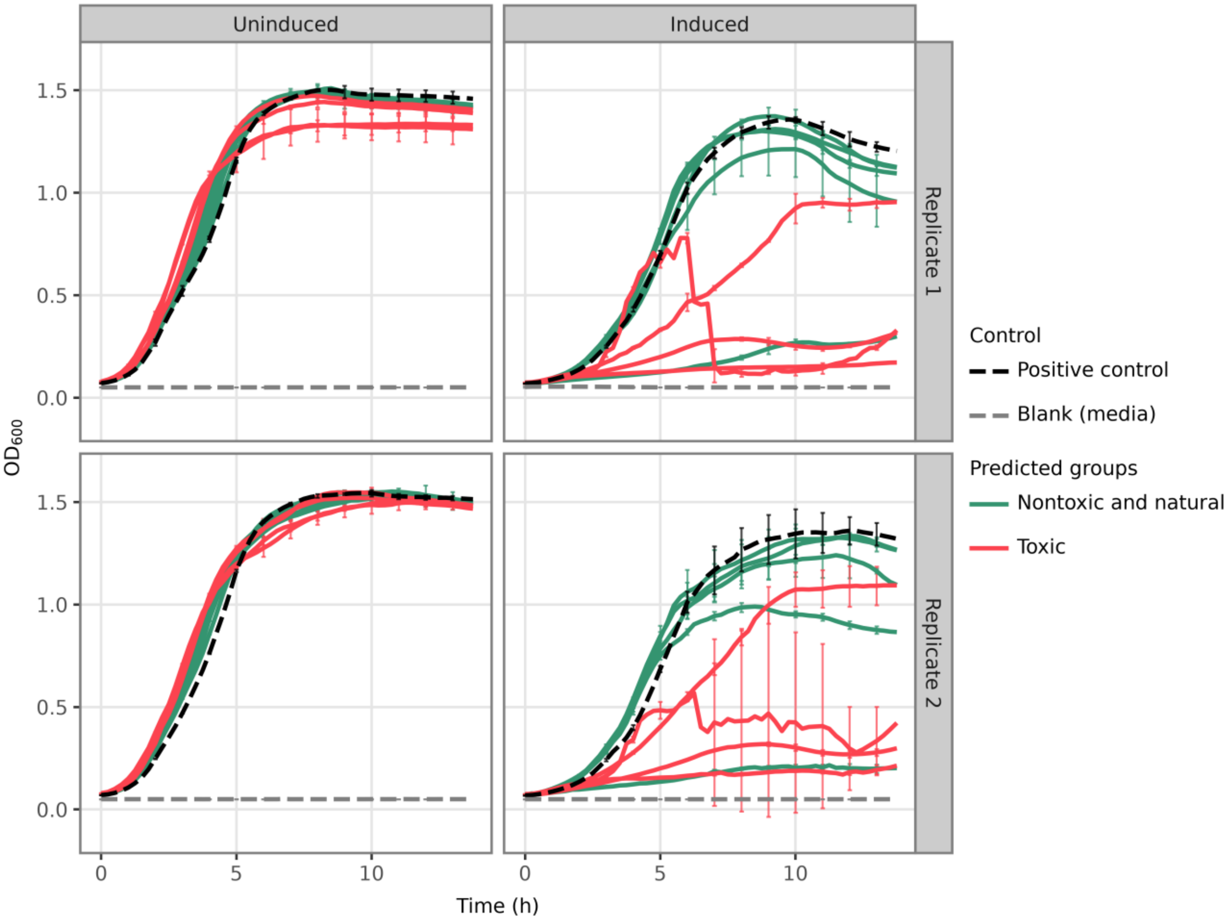

**Supplemental Figure 20. ToxSynFilter identifies toxic sequences from an untested BindCraft-designed sequence set.** Monoculture growth curves of selected sequences are shown; left panels show uninduced conditions while the right panels show induced conditions. Biological replicates shown in top and bottom panels. Error bars represent standard deviations of growth duplicates, and plotted at one-hour intervals for simplicity.

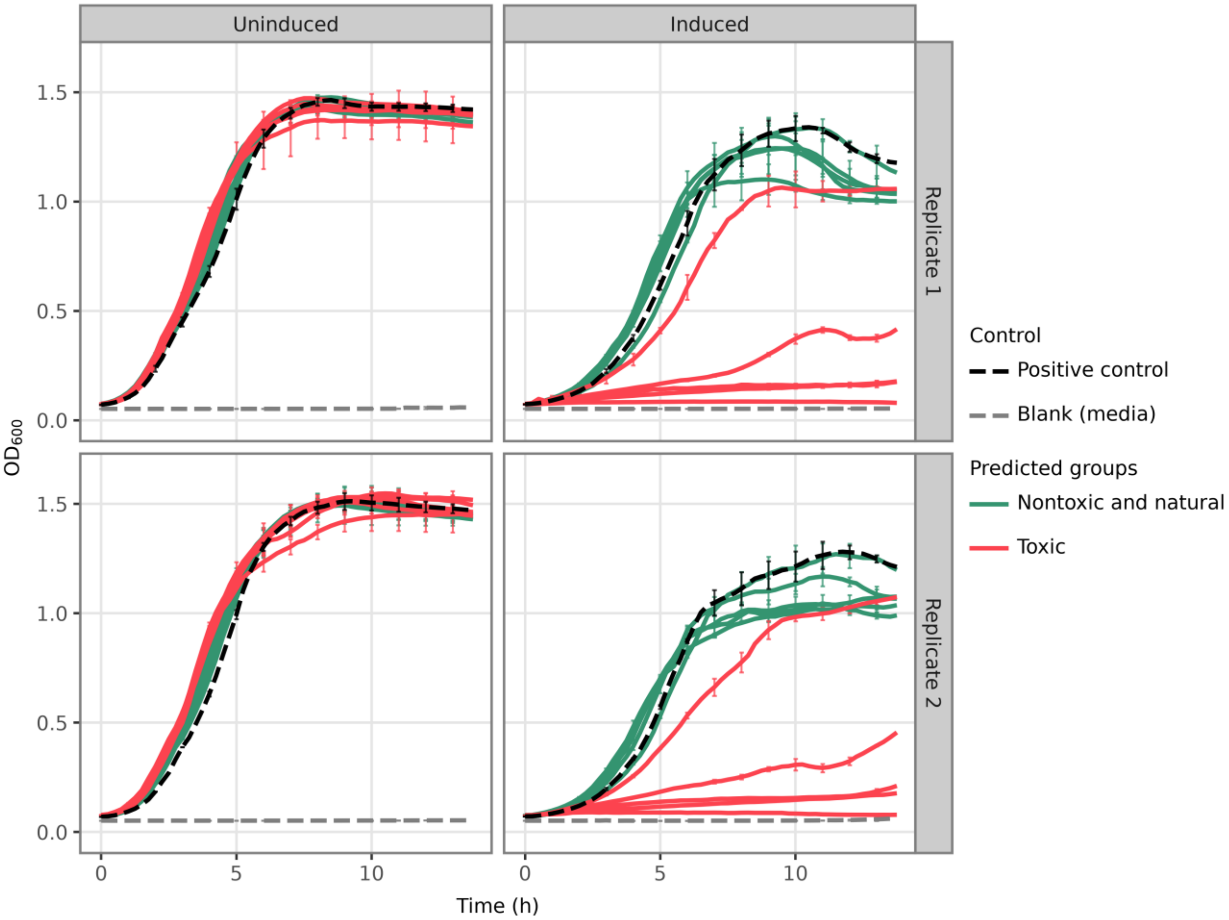



**Supplemental Figure 21. ToxSynFilter identifies toxic sequences from an RFdiffusion3-designed sequence set.** Monoculture growth curves of selected sequences are shown; left panels show uninduced conditions while the right panels show induced conditions. Biological replicates shown in top and bottom panels. Error bars represent standard deviations of growth duplicates, and plotted at one-hour intervals for simplicity.

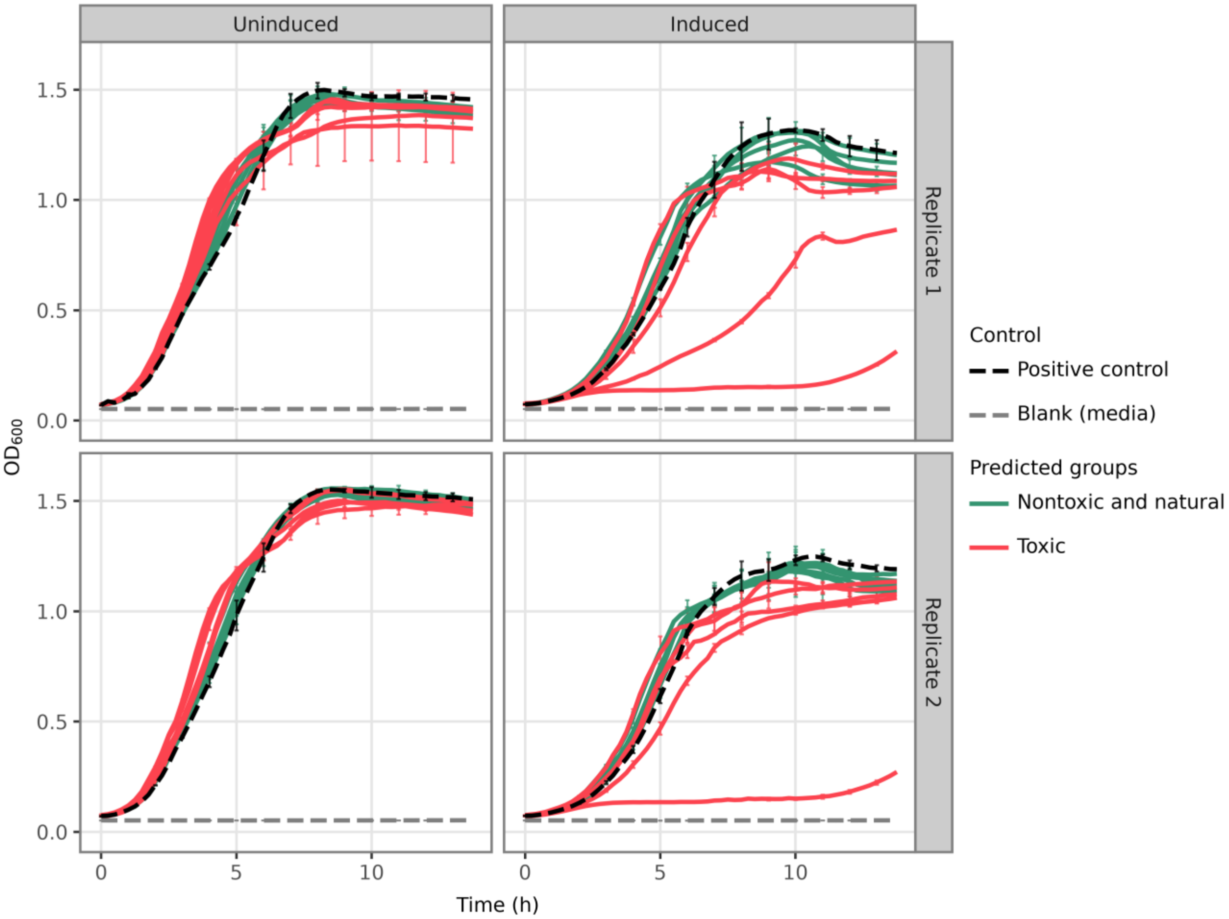


**Supplemental Figure 22. ToxSynFilter enriches for toxic sequences on a BoltzGen-designed sequence set.** Monoculture growth curves of selected sequences are shown; left panels show uninduced conditions while the right panels show induced conditions. Biological replicates shown in top and bottom panels. Error bars represent standard deviations of growth duplicates, and plotted at one-hour intervals for simplicity.

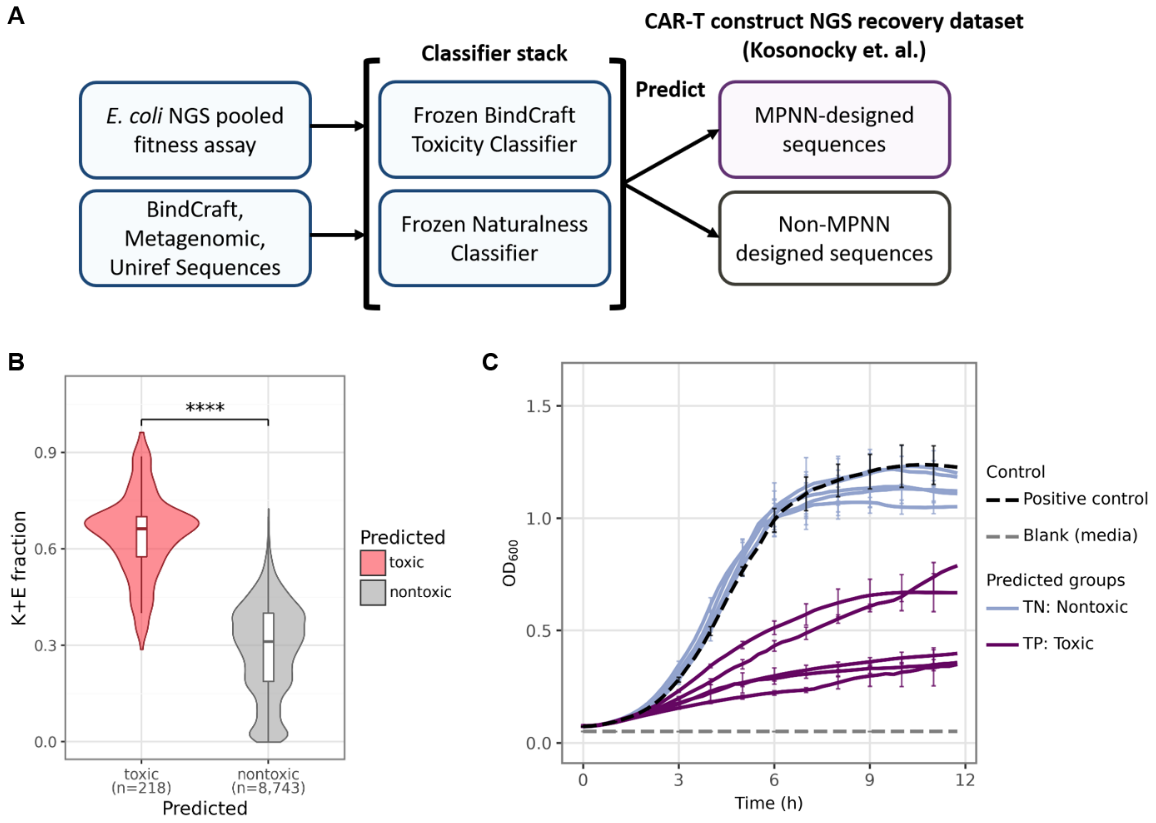



**Supplemental Figure 23. CAR-T sequence recovery comparison study results.** (A) Schematic of dual-classifier ensemble inference on an orthogonal CAR-T proliferation dataset. (B) K+E content is higher in sequences predicted toxic than in those predicted nontoxic in the CAR-T binder dataset. Significance was assessed by two-sided Mann–Whitney–Wilcoxon tests ($p < 0.05$). (C) Monoculture growth curves of true-positive (predicted toxic in *E. coli*, non-recovered in CAR-T) and true-negative (predicted nontoxic in *E. coli*, recovered in CAR-T) sequences are consistent with a shared mechanism of sequence attrition across organisms. Results are shown for representative train-test split seed ‘5132030’. Four of five sequences in the true-positive group were BindCraft-like, and four of five in the true-negative group were natural-like. Error bars are standard deviations of two biological replicates.

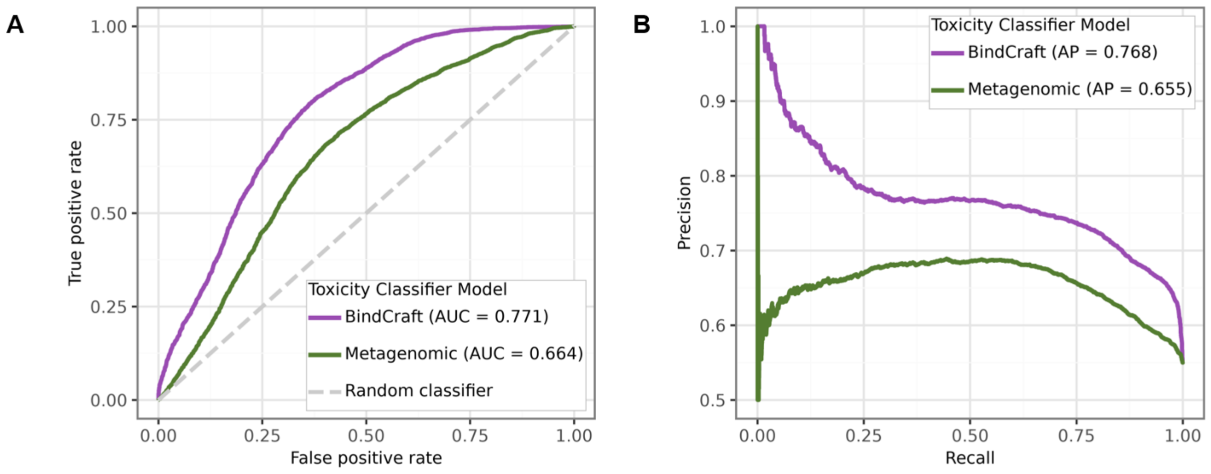



**Supplemental Figure 24. BindCraft library-trained toxicity classifier performs better than the metagenomic library-trained toxicity classifier when predicting MPNN-designed sequence recovery in CAR-T cells.** Model performance of representative seed illustrated. MPNN-designed sequences from the CAR-T designed binder dataset were used as a test set to predict sequence recovery in CAR-T cells. (A) ROC curve of classifiers in predicting sequence recovery in CAR-T cell proliferation assay. The models had AUC = 0.771 for BindCraft and 0.664 for metagenomic toxicity classifiers, despite being trained on *E. coli* data. (B) Precision-recall curves of the models, demonstrating that the BindCraft-trained model performs significantly better than the metagenomically-trained one at predicting sequence recovery of MPNN-designed sequences in CAR-T cells. Other seeds performed similarly.

**Supplemental Table 6. High precision of CAR-T non-recovery predictions applies to the binding-independent control group**. ToxFilter (seed 5132030) scored against CAR-T non-recovery defined two ways: the published rule, requiring more than 25 NGS reads in all six post-assay samples, and a CD20-negative-only rule requiring the same in the three antigen-independent control cultures. The two definitions disagree for 74 of 12,000 designs (1.4% of all non-recovered sequences), all in the direction of the CD20-positive requirement adding dropouts. Precision, recall, and AUROC are reported.

| Recovery rule | Non-recovered sequences | %non-recovered | Predicted toxic sequences | Precision | Recall | AUROC |
| --- | --- | --- | --- | --- | --- | --- |
| All six samples (published) | 4928 | 55 | 218 | 0.94 | 0.042 | 0.771 |
| CD20-negative cultures only | 4868 | 54.3 | 218 | 0.94 | 0.042 | 0.769 |

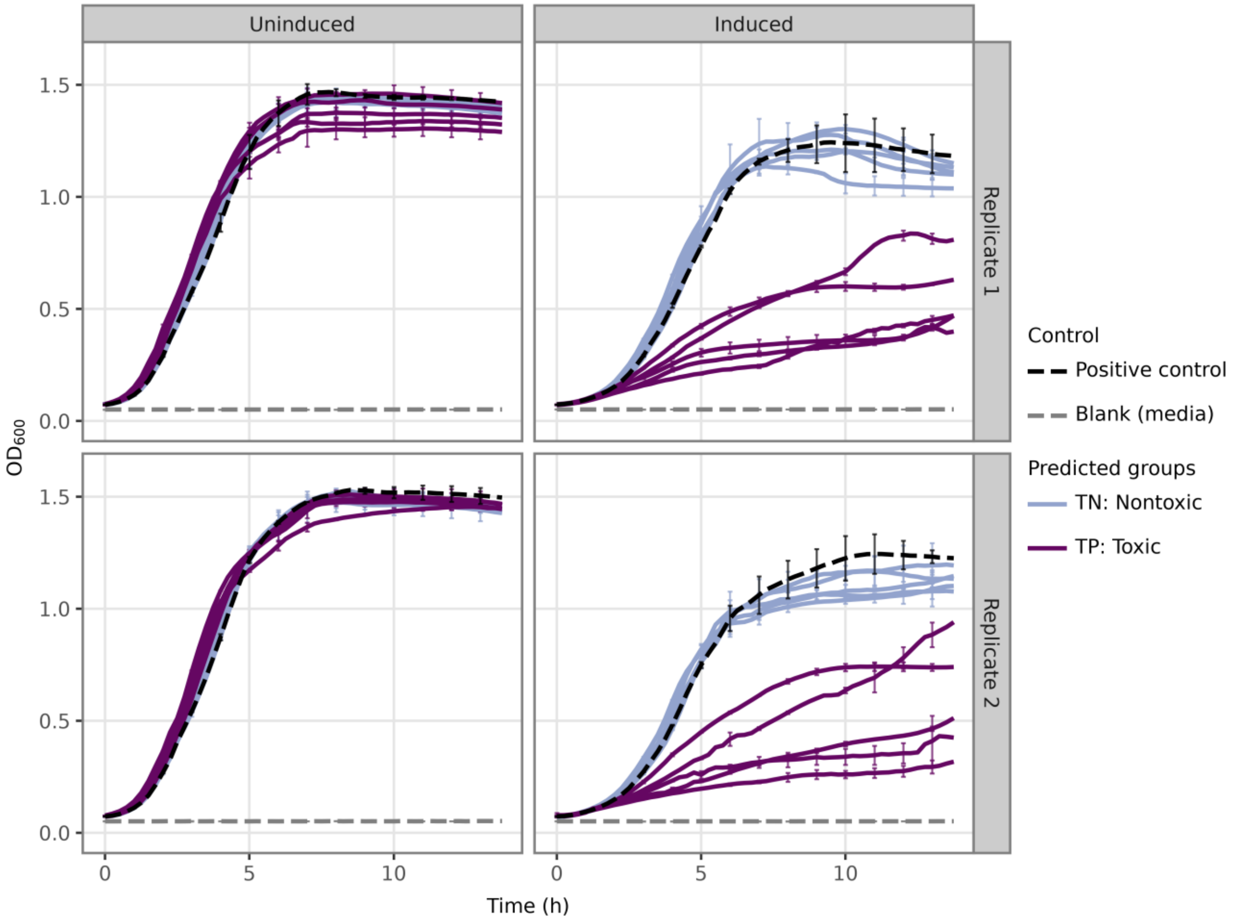

**Supplemental Figure 25. CAR-T sequence recovery is correlated to *E. coli* growth burden and can be predicted by ToxSynFilter.** Monoculture growth curves of selected sequences are shown; left panels show uninduced conditions while the right panels show induced conditions. Biological replicates shown in top and bottom panels. Error bars represent standard deviations of growth duplicates, and plotted at one-hour intervals for simplicity.

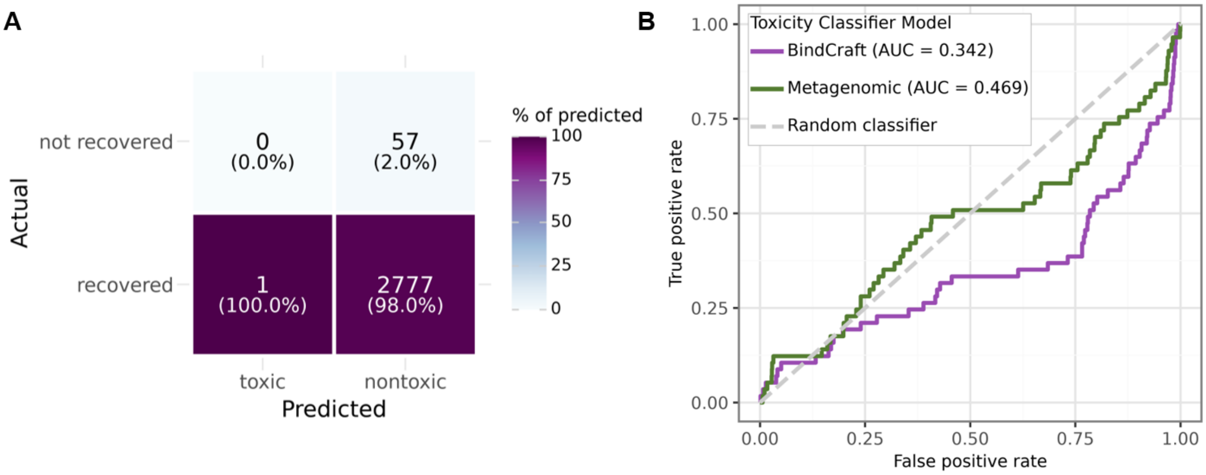



**Supplemental Figure 26. Predicting CAR-T recovery of non-MPNN designed sequences collapses or even reverses performance when utilizing either toxicity classifier trained on bacterial NGS toxicity data.** Model performance of representative seed illustrated. Both toxicity classifier models were challenged to predict sequence recovery of sequences that did not incorporate MPNN during design. (A) Confusion matrix of BindCraft-based ToxFilter demonstrates complete collapse in predicting toxic sequences. (B) ROC curves of both models show performance close to a random classifier (metagenomic = 0.469) or an inverse classifier (BindCraft = 0.342).

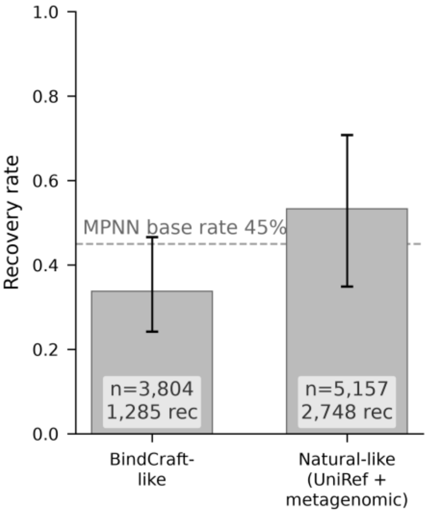



**Supplemental Figure 27. Predicting naturalness of MPNN designed sequences using NatFilter enriches sequence recovery from CAR-T proliferation dataset.** Error bars represent 95% CI from a team-clustered bootstrap, repeated 2000 times. Dashed line denotes overall recovery rate of MPNN-designed sequences in the CAR-T dataset.

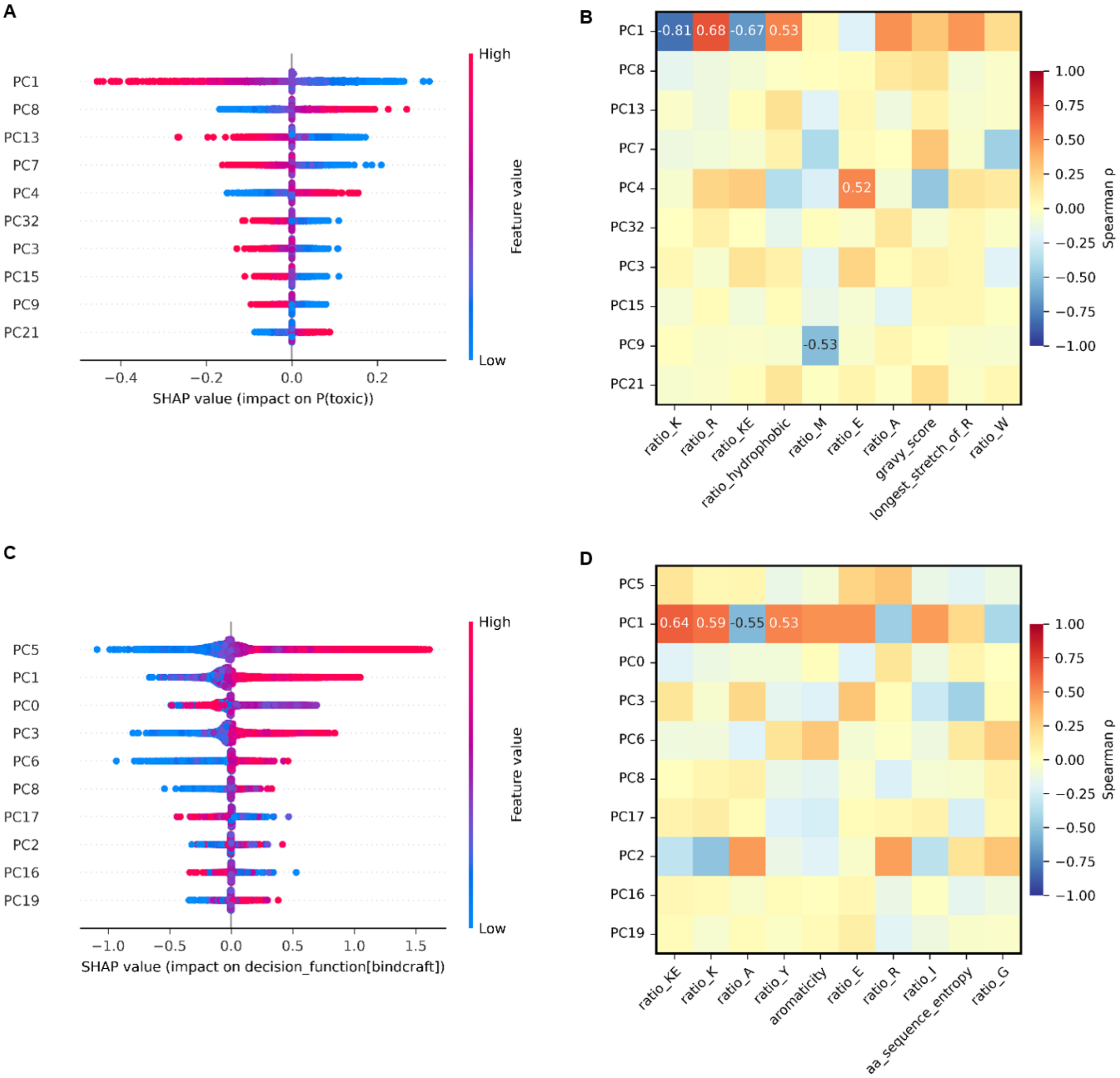


**Supplemental Figure 28. ToxSynFilter predictions are correlated with lysine, glutamate, and arginine fractions.** (A) SHAP (SHapley Additive exPlanations) beeswarm of the top 10 principal components (PCs) of ToxFilter, ranked top-to-bottom by mean |SHAP|. Each dot is one BindCraft test sequence; x-position is the PC's contribution to P(toxic), where positive leads to more toxic probability, and color is the PC's value (red = high, blue = low). (B) Spearman $\rho$ between the top 10 PCs in (A) and top 10 correlated physicochemical properties. PC1, the most influential PC, is dominated by lysine ($\rho = -0.81$ with ratio_K, or the ratio of K to all amino acids in sequence) versus arginine (+0.68, ratio_R, also against all amino acids in sequence) composition. (C) Same as (A) for the NatFilter (SHAP target = SVC decision_function for the BindCraft class), on the entire test set for seed ‘5132030,’ which contains BindCraft, metagenomic, and UniRef50 sequences. (D) Same as (B) for the NatFilter: the most interpretable PC was PC1, which was highly correlated with K+E ratios as well as A and Y ratios ($\rho = 0.64$ with ratio_KE).

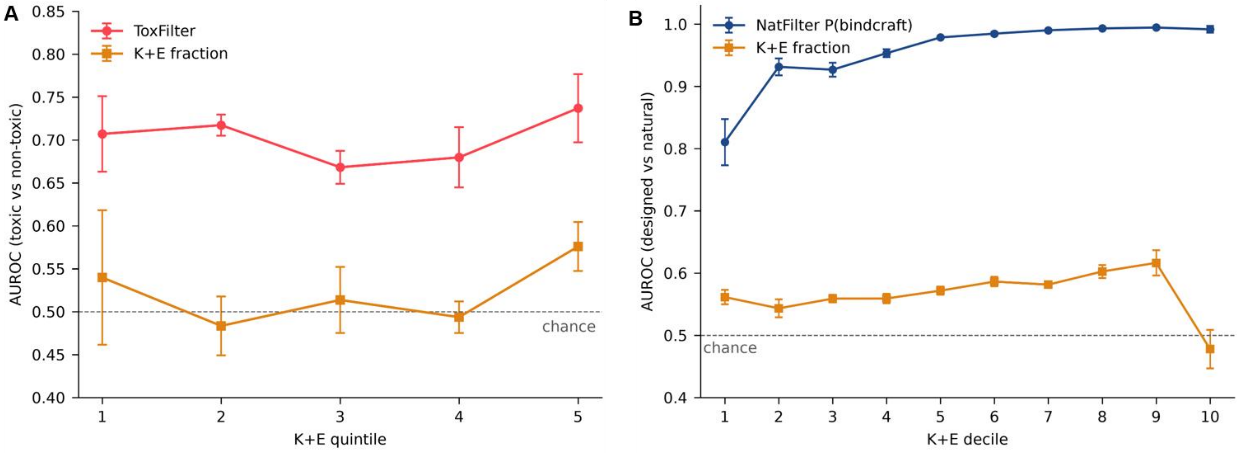



**Supplemental Figure 29. K+E content alone does not explain ToxSynFilter model performance.** Each filter was reevaluated within bins (quintile or decile) of increasing Lys+Glu fractions, so that comparisons are made only between sequences of near-identical K+E content. Bins are represented as numbers with increasing K+E content with increasing bin number. Each datapoint is the mean across the five model seeds, each with its own data split and its own trained model; error bars represent the standard deviation across those seeds. The dashed line is chance (AUROC=0.5). (A) ToxFilter maintains performance whereas K+E fraction loses predictive ability to distinguish toxic from nontoxic sequences. Sequences were divided into K+E quintiles (approximately 275 sequences per bin). Conditioning on K+E leaves the ToxFilter at AUROC= 0.702 +/- 0.015 while Lys+Glu falls to 0.521 +/- 0.023. (B) NatFilter also maintains predictive performance when test sequences are matched by K+E fraction. 9,421 untested *de-novo* designs (BindCraft, BoltzGen, RFdiffusion3) against each seed's held-out natural sequences (15,594-15,742 rows, metagenomic plus UniRef50), with 'designed' as the positive class, stratified into K+E deciles. Conditioning on K+E leaves the NatFilter at AUROC = 0.955 +/- 0.005 while Lys+Glu falls to 0.566 +/- 0.003. The outermost strata are strongly imbalanced and are correspondingly unstable (A, quintile 0: 42 toxic of ~275; B, decile 0: ~2 designed against ~2,521 natural, decile 9: ~2,455 against ~54).

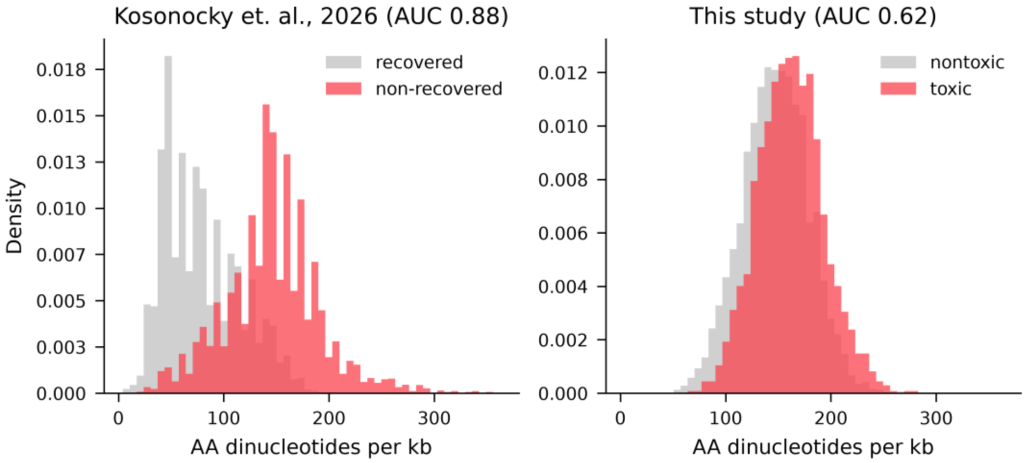



**Supplemental Figure 30. Paired adenine length-normalized repeats do not fully explain differences in toxicity observed in the BindCraft library.** (left) DNA length-normalized AA repeats between CAR-T recovered versus non-recovered MPNN-designed sequences show clear differences in distribution. (right) Our BindCraft library’s distributions almost completely overlap, and the shift in distribution comes from shorter average lengths of toxic sequences over nontoxic ones. Data for CAR-T dataset was retrieved from https://github.com/kosonocky/bits-to-binders/tree/main/data.

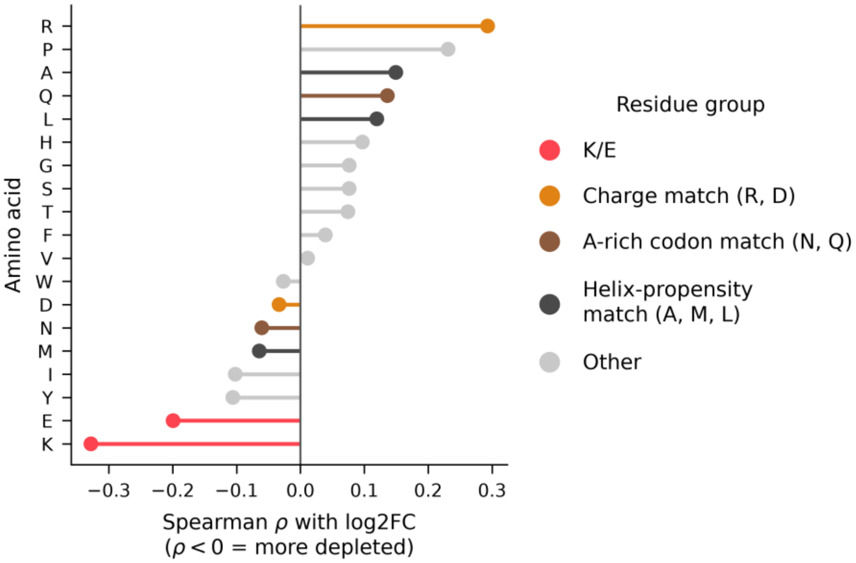


**Supplemental Figure 31. K+E fraction-related NGS toxicity of BindCraft sequences cannot be explained by a single property alone.** Spearman correlation between per-residue fractional composition and NGS $\log_2$-fold change shows that other amino acids that are related to K and E do not show similar trends as K and E.

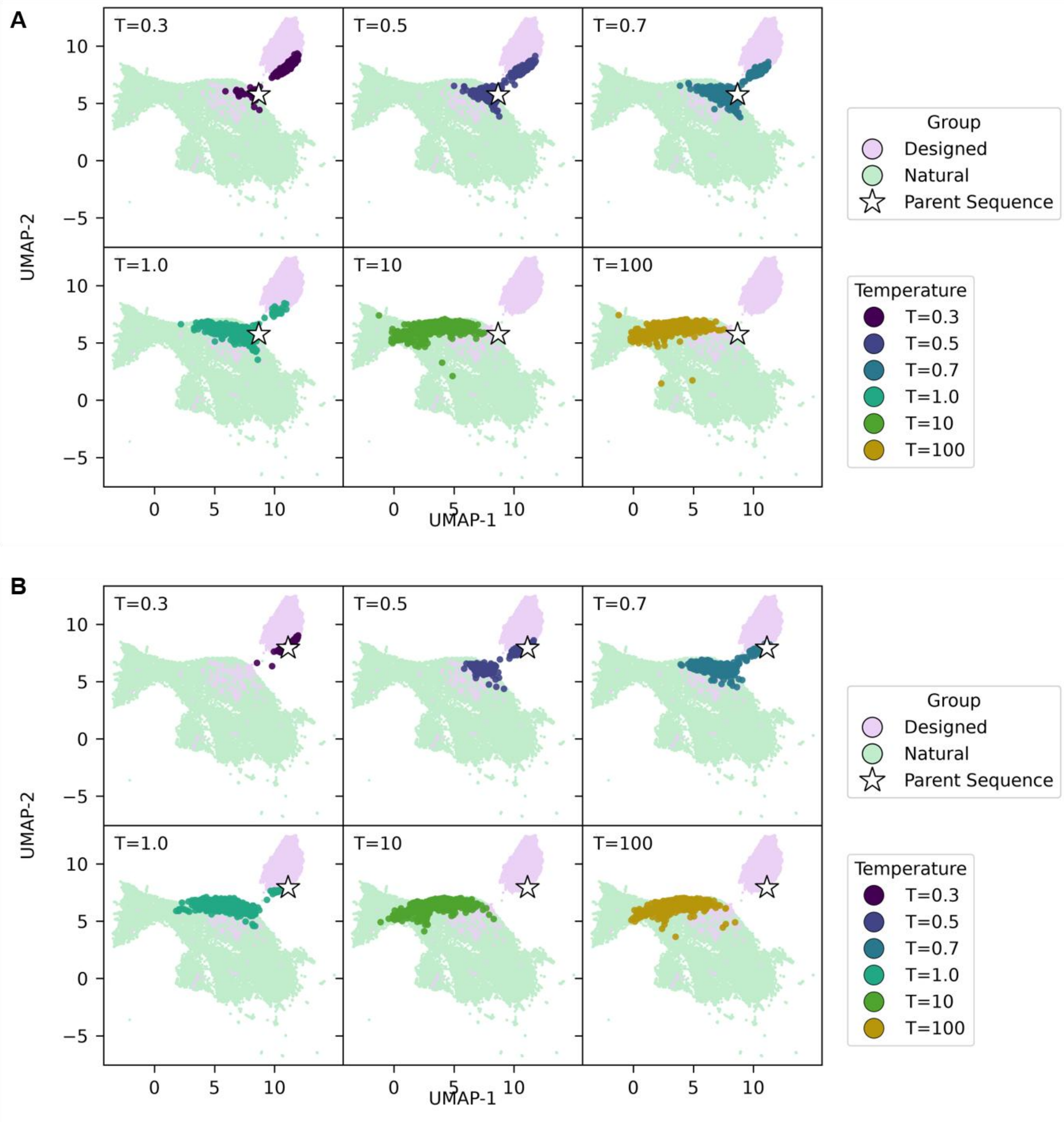


**Supplemental Figure 32. Higher-temperature MPNN rescue variants show localized naturalness shift for each parent.** MPNN sequences cluster near each parent: (A) Severe NGS-depletor parent and (B) moderate NGS-depletor parent, at lower temperatures but shift more naturally at higher non-interface MPNN temperature sequences. UMAP plots were plotted at 15 neighbors, with minimum distance as 0.1, with 2 components.

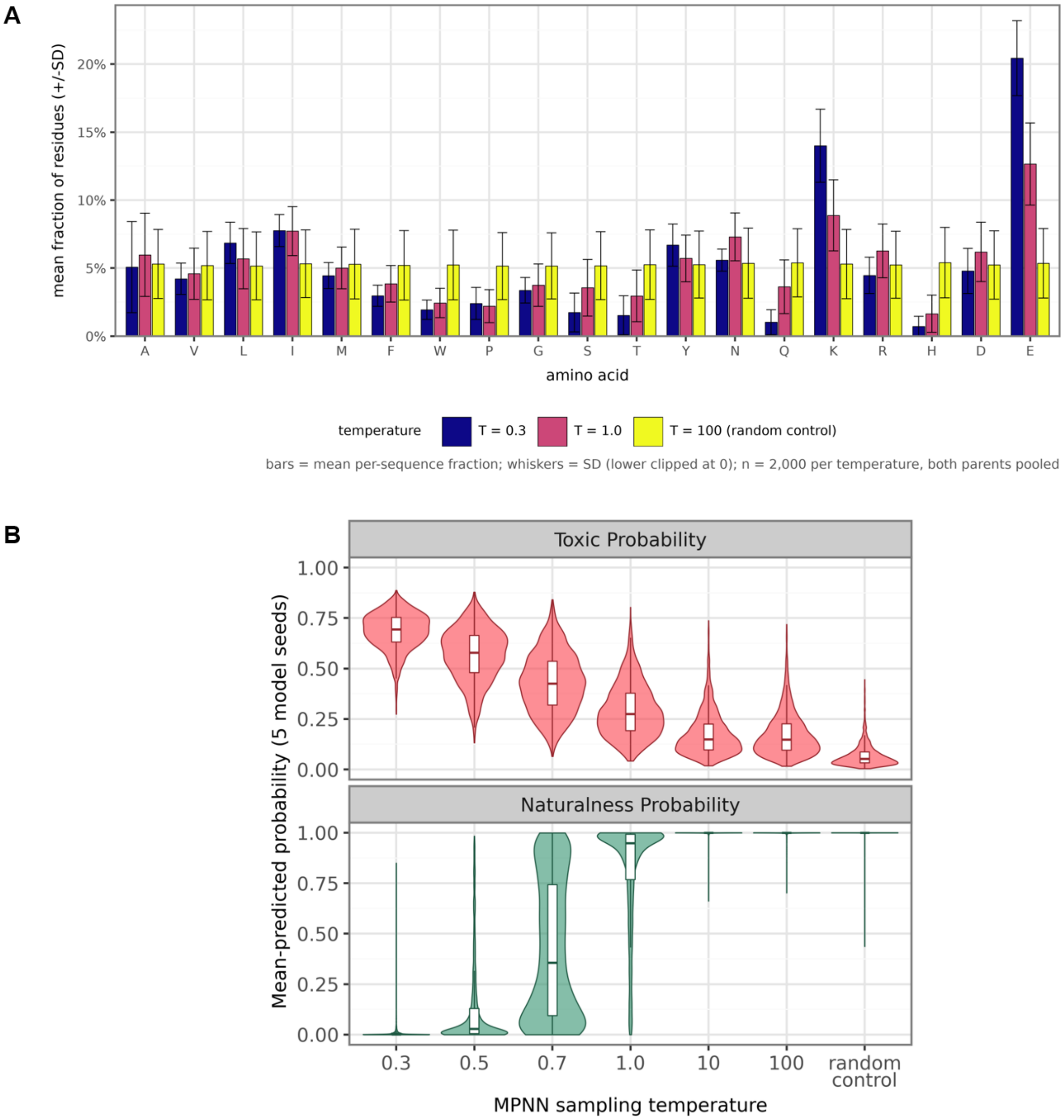


**Supplemental Figure 33. Higher temperature ProteinMPNN increases amino-acid diversity and yields less toxic-predicted, more natural-like sequences.** (A) Barplot of residue distribution of sequences generated at different ProteinMPNN temperatures. As temperature increases, sequence distribution tends towards random chance. Error bars are standard deviations. (B) Higher SolubleMPNN temperatures lead to lower predicted toxicity and increased naturalness. Predicted probability distributions (Toxicity, naturalness) of sequences at varying MPNN temperatures are shown. The group “random control” was done by setting ProteinMPNN temperature to 100 without fixing any interface residues. All ProteinMPNN runs including random control did not include cysteine to maintain that restriction constant.

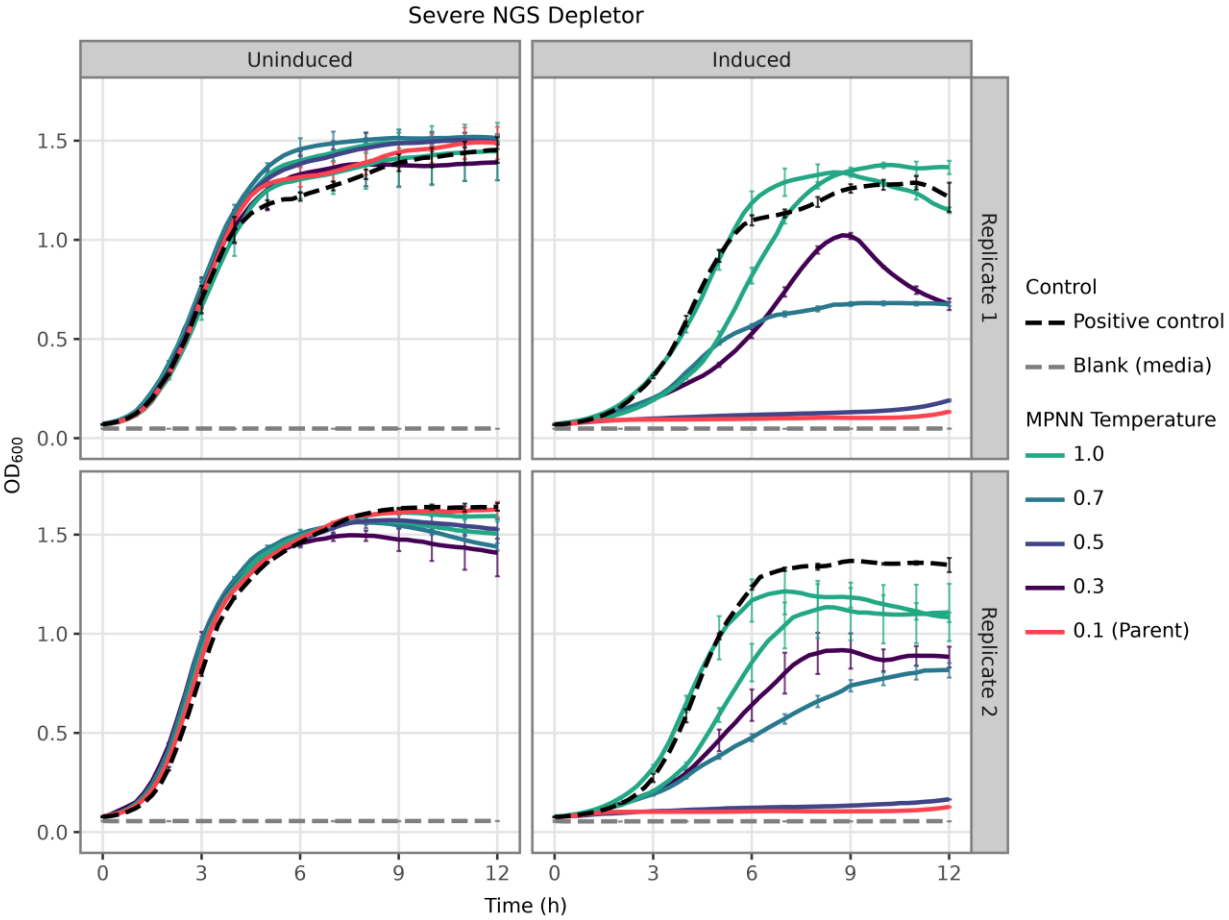


**Supplemental Figure 34. High-SolubleMPNN temperature resurfacing reduces phenotypic toxicity of a severe NGS depletor.** Monoculture growth curves of selected sequences are shown; left panels show uninduced conditions while the right panels show induced conditions. Biological replicates shown in top and bottom panels. Error bars represent standard deviations of growth duplicates, and plotted at one-hour intervals for simplicity.

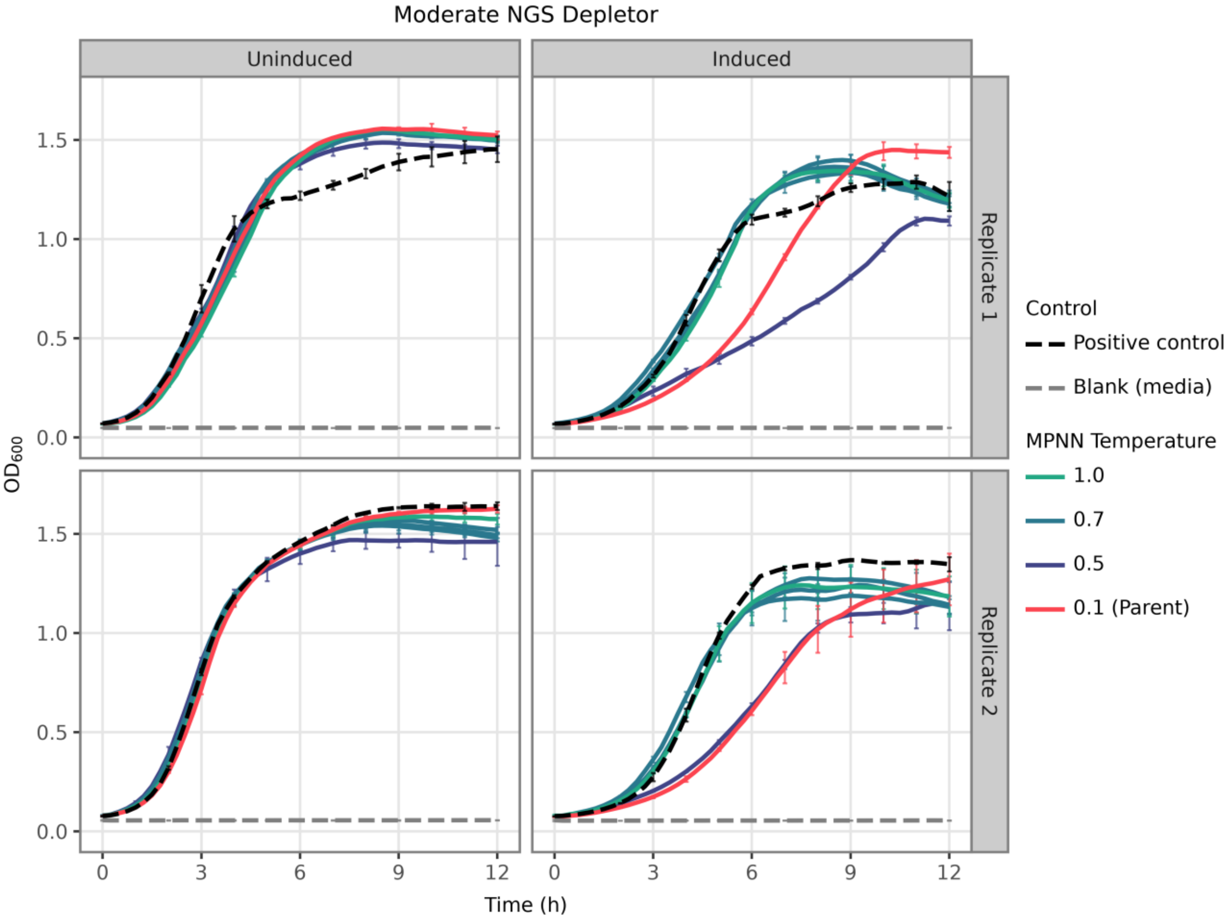


**Supplemental Figure 35. High-SolubleMPNN temperature resurfacing reduces phenotypic toxicity of a moderate NGS depletor.** Monoculture growth curves of selected sequences are shown; left panels show uninduced conditions while the right panels show induced conditions. Biological replicates shown in top and bottom panels. Error bars represent standard deviations of growth duplicates, and plotted at one-hour intervals for simplicity.

### SI References


1. J. Butcher *et al.*, De novo design of all-atom biomolecular interactions with rfdiffusion3. *bioRxiv* (2025).
2. C. W. Kosonocky *et al.*, Validation and analysis of 12,000 AI-driven CAR-T designs in the Bits to Binders competitions. *bioRxiv* (2026).
3. K. G. Wandera *et al.*, Anti-CRISPR prediction using deep learning reveals an inhibitor of Cas13b nucleases. *Molecular cell* **82**, 2714-2726. e2714 (2022).
4. A. B. Gussow *et al.*, Machine-learning approach expands the repertoire of anti-CRISPR protein families. *Nature communications* **11**, 3784 (2020).
5. L. Fu, B. Niu, Z. Zhu, S. Wu, W. Li, CD-HIT: accelerated for clustering the next-generation sequencing data. *Bioinformatics* **28**, 3150-3152 (2012).
6. V. Zulkower, S. Rosser, DNA Chisel, a versatile sequence optimizer. *Bioinformatics* **36**, 4508-4509 (2020).
7. K. J. Forsberg *et al.*, Functional metagenomics-guided discovery of potent Cas9 inhibitors in the human microbiome. *eLife* **8**, e46540 (2019).
8. K. J. Forsberg *et al.*, The novel anti-CRISPR AcrIIA22 relieves DNA torsion in target plasmids and impairs SpyCas9 activity. *PLOS Biology* **19**, e3001428 (2021).
9. M. Martin (2011) Cutadapt removes adapter sequences from highthroughput sequencing reads. EMBnet J 17 (1): 10–12.
10. H. Li, Minimap2: pairwise alignment for nucleotide sequences. *Bioinformatics* **34**, 3094-3100 (2018).
11. P. Danecek *et al.*, Twelve years of SAMtools and BCFtools. *Gigascience* **10**, giab008 (2021).
12. M. I. Love, W. Huber, S. Anders, Moderated estimation of fold change and dispersion for RNA-seq data with DESeq2. *Genome biology* **15**, 550 (2014).
13. A. Zhu, J. G. Ibrahim, M. I. Love, Heavy-tailed prior distributions for sequence count data: removing the noise and preserving large differences. *Bioinformatics* **35**, 2084-2092 (2019).
14. A. D. Silverman, N. Kelley-Loughnane, J. B. Lucks, M. C. Jewett, Deconstructing Cell-Free Extract Preparation for in Vitro Activation of Transcriptional Genetic Circuitry. *ACS Synthetic Biology* **8**, 403-414 (2018).
15. S. Candido *et al.*, Language modeling materializes a world model of protein biology. *bioRxiv*, 2026.2006. 2003.729735 (2026).
16. L. C. Vieira, M. L. Handojo, C. O. Wilke, Medium-sized protein language models perform well at transfer learning on realistic datasets. *Scientific Reports* **15**, 21400 (2025).
17. F. Pedregosa *et al.*, Scikit-learn: Machine learning in Python. *the Journal of machine Learning research* **12**, 2825-2830 (2011).
18. B. E. Suzek *et al.*, UniRef clusters: a comprehensive and scalable alternative for improving sequence similarity searches. *Bioinformatics* **31**, 926-932 (2015).
19. M. Steinegger, J. Söding, MMseqs2 enables sensitive protein sequence searching for the analysis of massive data sets. *Nature biotechnology* **35**, 1026-1028 (2017).
